# A Structured Agentic AI Workflow for Mechanistic Model Discovery

**DOI:** 10.64898/2026.12.28.777204

**Authors:** Havilah Neujahr, Rodolfo Blanco-Rodriguez, Esteban A. Hernandez-Vargas

## Abstract

Mechanistic modeling is essential for understanding complex biological systems, yet constructing and calibrating mechanistically interpretable models remains a time-consuming, expert-driven process. Here, we introduce a structured agentic AI workflow for mechanistic model construction, parameter calibration, and iterative refinement. The workflow integrates domain knowledge, mathematical constraints, and computational optimization to guide the development of interpretable models.

We first evaluate the workflow using two established benchmark systems: a three-species Lotka–Volterra model and a seven-metabolite glycolysis model. Across three independent runs, the workflow successfully recovers the underlying model structures and their corresponding parameter meanings. We then apply the framework to influenza infection data in mice, where qualitative dynamical signatures—including onset, peak timing and magnitude, trajectory shape, and return to baseline—are explicitly extracted from experimental data and incorporated into the model refinement process. This approach yields a 21-equation mechanistic model describing viral dynamics, immune-cell responses, and cytokine regulation, reproducing 72 of 99 identified qualitative signatures.

By combining structured agentic reasoning with qualitative dynamical information, this framework provides a systematic approach to constructing and calibrating complex mechanistic models, bridging experimental observations and interpretable mathematical representations. As these systems mature, the rate-limiting step in mechanistic biology will shift from constructing models to discriminating between the mechanisms they propose.

## Introduction

Mechanistic modeling, such as ordinary differential equations (ODE), has provided a way for researchers to form mathematical hypotheses to explain the mechanisms behind a system, how variables and parameters possibly interact with one another individually and system-wide, make predictions, determine conditions under which a system will or will not be stable, as well as explore alternative outcomes if interactions or conditions are changed. Across engineering and the physical sciences, ODE modeling has been foundational to the analysis of mechanical, chemical, and electrical oscillations; power systems; and atmospheric convection^1^. Throughout different fields in biology, ODEs have served as the foundation for key models.

In ecology, the Lotka-Volterra model^2,3^ describes how the dynamics between a predator and its prey influence population fluctuations. In biophysics, the Hodgkin-Huxley model^4^ describes how action potentials are generated and propagated along a nerve via voltage-gated sodium and potassium channels. Ordinary differential equations have also been used to explain metabolic oscillations in yeast models^5,6^, explore treatment failure and success in cancer immunotherapy^7^, as well as investigate bacterial cell differentiation^8^. Mathematical modeling has also been instrumental to the study of viral infections, providing key insight into disease spread^9^, disease progression^10^, and host immune responses^10–18^.

Development of a novel mechanistic model can be a slow process. In order to accomplish this, the researcher needs to understand the process being modeled, as well as the mathematical underpinnings involved with ordinary differential equations^19^. In addition to determining how variables interact with one another, the form those interactions should take mathematically, and what parameters drive the system, researchers must also ensure the system is domain-accurate, parameters are domain-realistic, and that the system is fully-connected; and with more states added to a system, the more complicated this process becomes^20^. All of this requires the researcher to extensively explore the literature concerning the subject the researcher wishes to model, which is another time-intensive task in the modeling process due to the rapid advancement of science and scientific literature^21^. After all of this, once the model has been constructed and fit to the data of interest, the researcher must then make a judgment call on how well or not well the model fits the data, with bad fits being left for the researcher to decide whether the problem lies with a missing or incorrect mechanism within the model, poor parameter estimation, or failure of the optimizer to converge^22^.

In recent years, artificial intelligence (AI) has presented itself as an extremely powerful tool with capabilities ranging from generative AI, which produces content based off of user prompting and direction, to agentic AI, which autonomously generates content in pursuit of accomplishing a user-specified goal^23^. Both generative AI and agentic AI have the ability to search literature from across domains, including theory, application, and domain-specific experimental studies, to produce content relevant to a user’s prompt; however, agentic AI can actively adjust and adapt itself to integrate information autonomously to meet a user-specified end goal^24^. This ability to synthesize and pivot without user prompting positions agentic AI as the ideal tool to mitigate some of the aforementioned challenges in mechanistic model development. In the past, these problems might have been addressed through mathematicians and subject domain experts working together and leaning on the other’s knowledge and expertise; however, with the development of agentic AI, decades of experience and knowledge can be accessed immediately and used to piece together complex mathematical models that hold meaningful, domain-specific relevance.

To date, the use of agentic AI to develop novel mechanistic models has not formally occurred; however, major steps have been taken to start incorporating it. Early work has been done to incorporate large language models in the development of mechanistic models of biological signaling pathways where users provide text descriptions to describe their desired model, but any model development remains restricted to equation terms and interactions that have already been pre-defined or specified by the user^25^. Similar to Arakane et al^25^, Ruscone et al^26^ integrate agentic AI with pre-established computational biology tools and libraries to develop mechanistic models within systems biology; however, model development relies heavily on interactions already included within the computational biology servers and user direction rather than novel mechanistic model discovery. More recent work^27^, using OpenAI’s ChatGPT as the agent, developed a framework to fit mathematical models to experimental data without user feedback and intervention; however, users were still required to specify that the agent use or modify known mathematical models to accomplish the specified goal, and the overall purpose behind the framework was broad, autonomous equation discovery and empirical model fitting rather than specific novel mechanistic model development. Beyond this, other work is being done to utilize agentic AI to aid in the analysis of user-provided mechanistic model in drug-therapy predictions^28^, improve parameter estimation and guide parameter bound search spaces in a pre-specifed ODE model^29^, as well as investigate, simulate, and interpret set ODE models across different biological domains through a natural language interface^30^. Krongauz et al^31^ demonstrate one of the most direct applications of agentic AI use to develop complex mechanistic models, with agentic AI being used to incorporate literature-derived background and constraints in conjunction with symbolic regression to generate biological ODE systems.

With the rapid advancement of different AI platforms, the ability to incorporate and synthesize knowledge across different fields has reached a level never before seen and presents a unique opportunity to further advance complex mechanistic model development using agentic AI. Here, we present a structured plan for building complex, mechanistic models through the use of Anthropic’s Claude Code (Opus 5 and 5.5 Pro). This plan presents a unique opportunity to incorporate domain-specific knowledge to mechanistic modeling and autonomize model development while maintaining user involvement. For proof of concept, we apply our plan to two, known testbed models from different subject domains (3-predator Lotka-Volterra model and 7-metabolite glycolysis model^32^), and as a case study, we apply our plan to data obtained from mice infected with influenza virus A/Puerto Rico/8/34, H1N1^33^. Our plan successfully reconstructs both testbed models and develops a fully connected, 21-compartment system of ordinary differential equations that captures the dynamics of influenza infection, including virus dynamics, the innate immune response, and the adaptive immune response.

## Results

A structured plan to build sound mechanistic models was developed and implemented on a 3-predator Lotka-Volterra model, a 7-metabolite glycolysis model, and a 21-compartment influenza infection model (influenza infection model). We compared two different approaches for mechanistic model development: iterative prompting within the same context window and the proposed structured plan.

Figure 1 shows the difference in prompting strategy between iterative refinement versus refinement via our structured plan. With iterative prompt refinement, as seen in Panel A, the agentic AI processes the data, prompt, domain context, the goal (development of a mechanistic model), rules (evidence-based term and parameter justification), structural constraints (fully-connected system, no sinks), and guardrails (no addition of latent variables to satisfy constraints, model correctness is determined by matching data kinetics instead of minimizing the cost) to generate and fit a model that the user is responsible for assessing. If the user determines that the produced model matches the data kinetics, and all rules, constraints, and guardrails were observed by the agent, then the model is accepted and finalized. If the user determines that the produced model does not match the kinetics, rules were broken, constraints disregarded, and/or guardrails were not observed, then the user must formulate a prompt refinement to address and point out where the fitted trajectory misses data kinetics, as well as remind the agent of the context, goal, rules, constraints, and guardrails when the it deviates. With a structured plan, as in Panel B, the agentic AI processes the prompt and the plan containing the goal, data processing protocol, rules, constraints, and guardrails that must be observed by the AI. The agentic AI processes the initial prompt and plan to generate and fit a mechanistic model that meets all the criteria specified within the structured plan. Regular back-referencing to the plan allows the agentic AI to assess model fit and determine whether the fitted trajectories match the kinetics. If the AI determines the plan requirements have been satisfied, the final fitted model and recommendation to terminate the model building process are presented to the user for final acceptance, otherwise, the agentic AI proposes changes to the model structure and/or parameter bounds to capture the data kinetic. In addition to accepting or rejecting proposals made by the agent, the user can also guide where the fit isn’t matching the kinetics without needing to remind the agent of the end goal, rules, constraints, or guardrails. The implementation of the structured plan can be found in the Algorithm 1 box in the Methods section.

**Figure 1.**
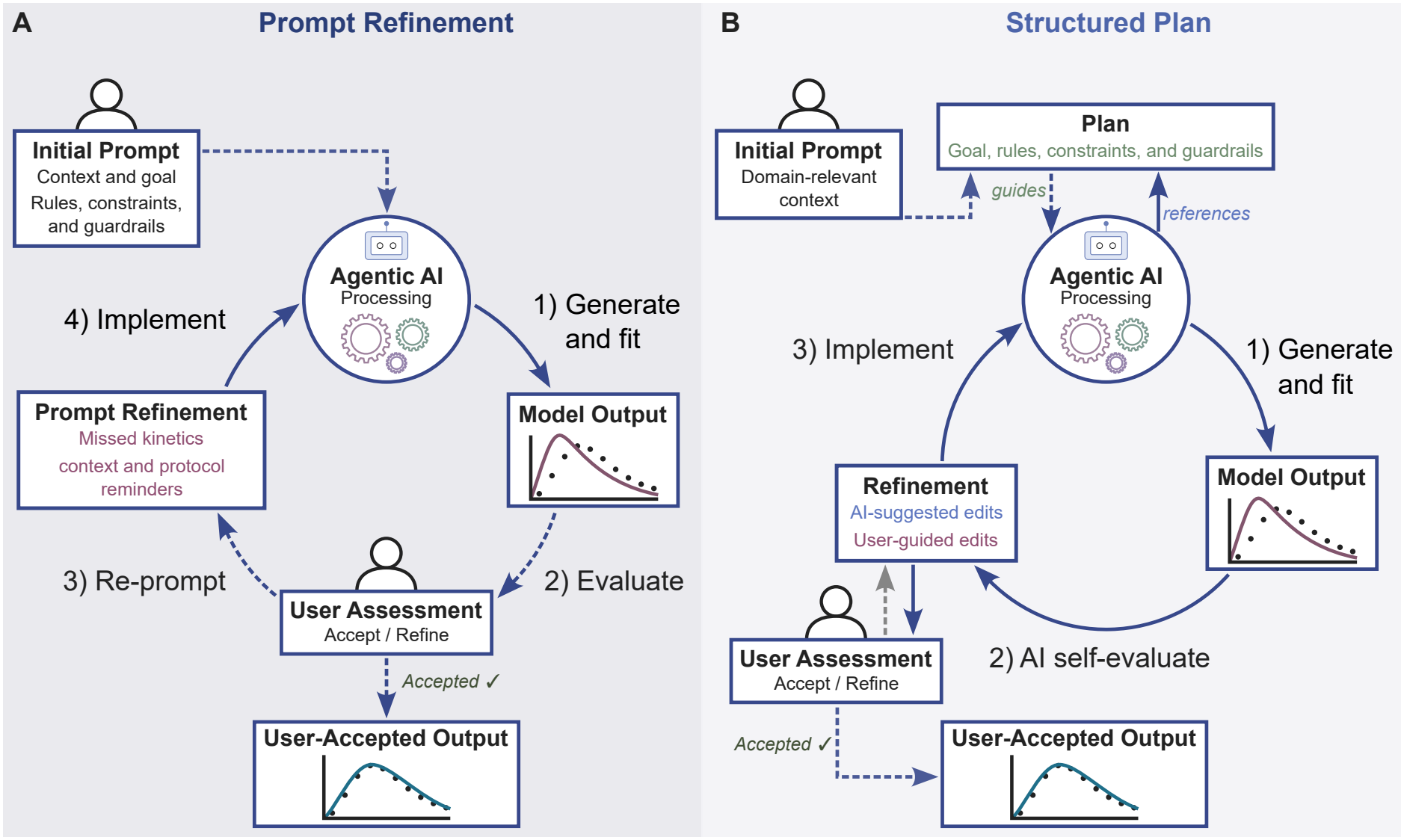
Comparison between iterative prompt refinement strategy and plan-guided refinement in mechanistic model development using agentic AI. **Panel A** presents the process of mechanistic model development through agentic AI via iterative prompt refinement where the user sends an initial prompt to the agentic AI model with the domain-context relevant to the data and the protocol. **Panel B** presents the process of mechanistic model development through agentic AI via a structured plan where the user feeds both an initial, domain-relevant prompt and a plan containing the protocol that must be observed by the agent. For both panels, continuous arrows represent the stages fully-automated by the agentic AI and dashed arrows represent the stages where direct user interaction and feedback are required. In Panel B, the gray, dashed arrow represents that users interact more minimalistically in the presence of a structured plan.

Work has been done over the years to create a more formalized mechanistic model development workflow^34–36^; however, the implementation of these workflows still require that each step be processed by the researcher. Extending the model development process laid out by Nguyen and Hernandez-Vargas^36^, we include distinct phases in our plan to address each step of the model development process. In total, there are seven phases (Phase 0-Phase 6) in our plan. Figure 2 shows the internal schematic the agentic AI follows as it processes the plan.

**Figure 2.**
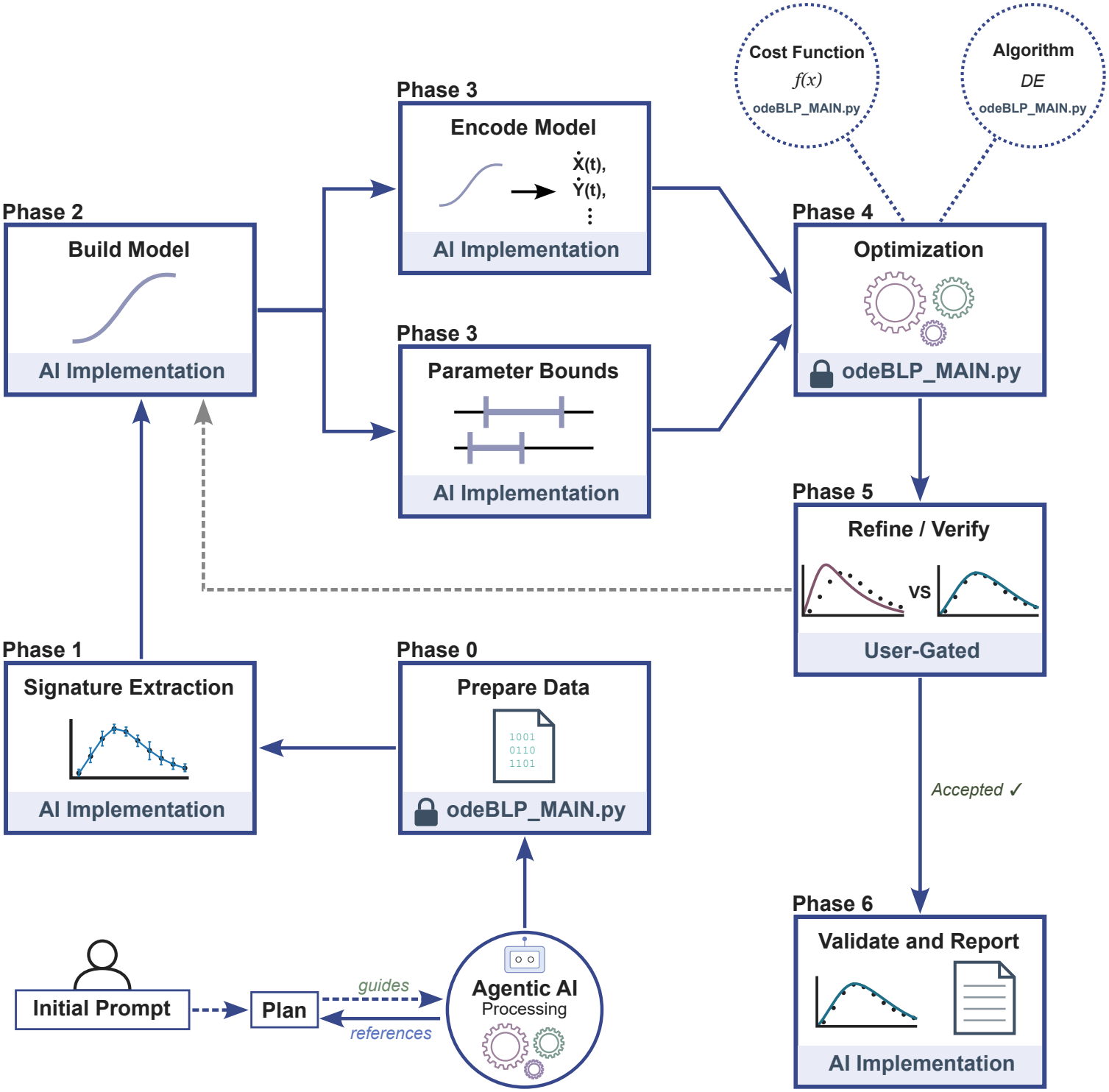
Internal workflow and phases directed by the plan. Internal workflow of the agentic AI as it processes a user’s prompt via our structured plan. In total, there are seven phases of the plan. Continuous arrows represent the automated AI process, and dashed arrows represent the stages where direct user interaction and feedback, as well as plan guidance, are required. The dashed gray arrow represents the stage at which the user interacts more minimalistically with the agent. The blue dotted lines and circles represent fixed solver engine components that the agentic AI calls on directly using `odeBLP_MAIN.py` to fit the mechanistic model.

**Figure 3.**
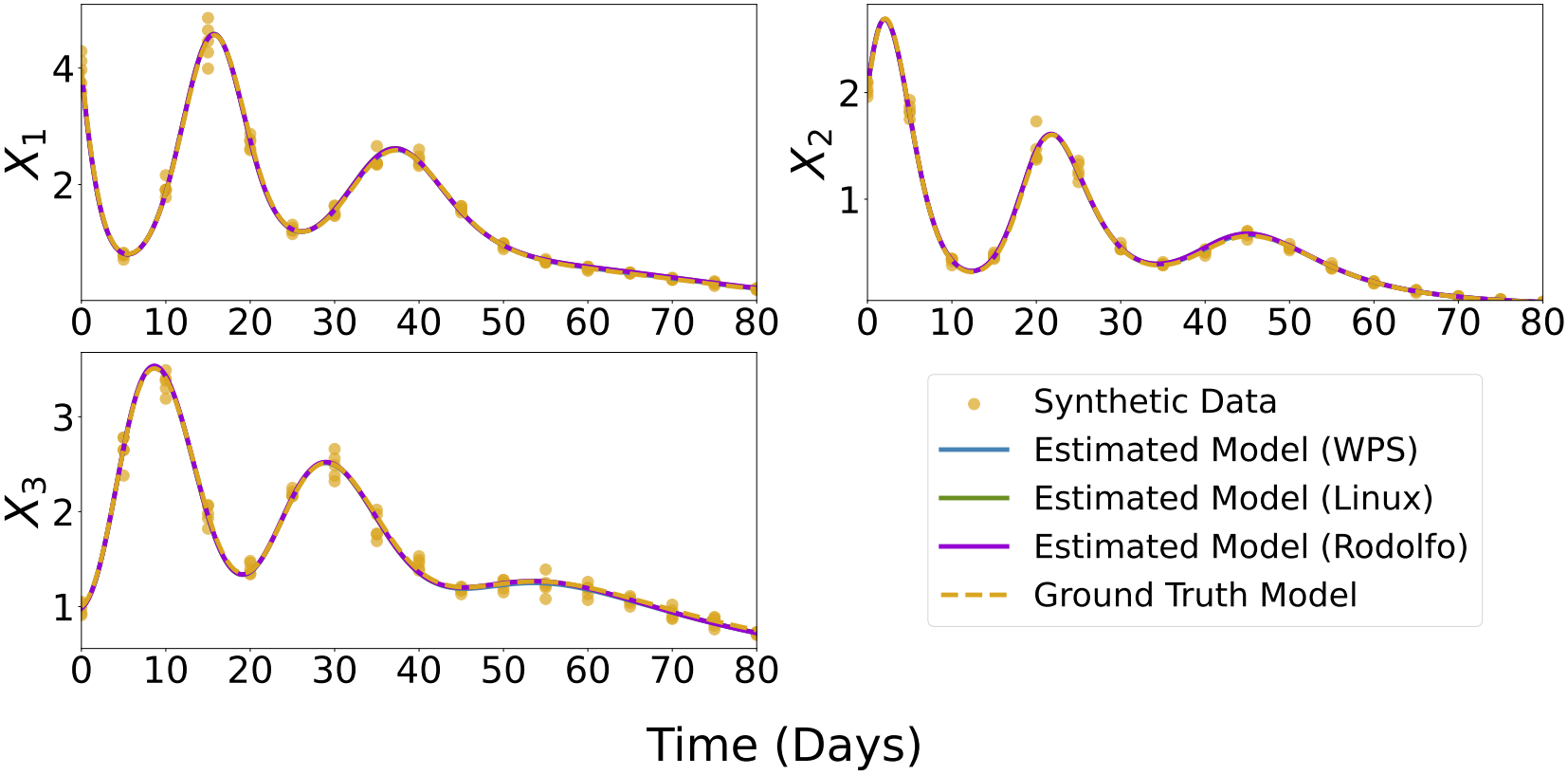
Fitted trajectories for ground truth and estimated Lotka-Volterra models. Three-predator Lotka-Volterra dynamics modeled under each of the systems developed using the structured plan compared to the ground-truth model (dashed yellow line). Solid blue, green, and purple lines correspond to the independent runs under Windows PowerShell (WPS), Ubuntu, and Linux Mint, respectively.

**Figure 4.**
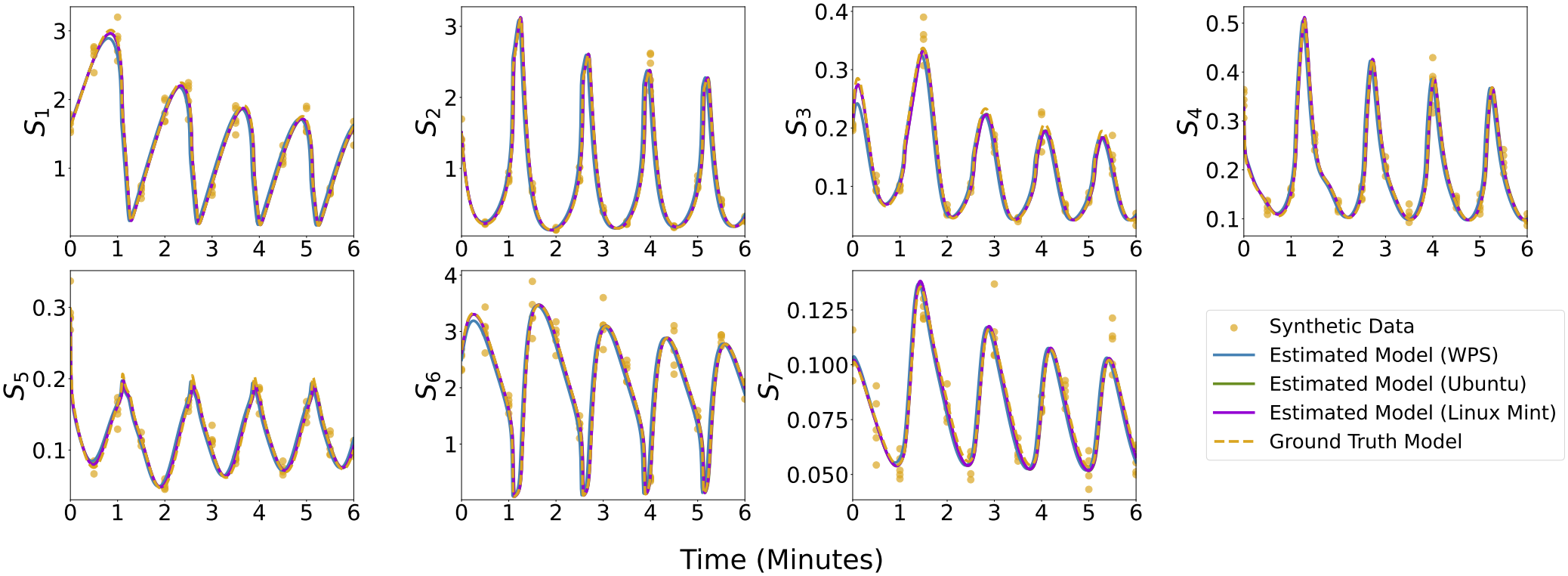
Fitted trajectories for ground truth and estimated glycolysis models. Seven-metabolite glycolysis dynamics modeled under each of the systems developed using the structured plan compared to the ground-truth model (dashed yellow line). Solid blue, green, and purple lines correspond to the independent runs under Windows PowerShell (WPS), Ubuntu, and Linux Mint, respectively.

The initial phase (Phase 0) instructs the agent to call on specific functions within `odeBLP_MAIN.py` to extract and process all state and time variables(s) in a consistent manner. The next phases (Phases 1-3) are all implemented by the agent, independent of `odeBLP_MAIN.py`, and are responsible for directing the extraction of the kinetic signatures of the data (Phase 1); building the system of ODEs from the kinetics signatures, literature-based evidence, and internal reasoning (Phase 2); as well as encoding the model and constructing the parameter search bounds, respectively (Phase 3). The following phase (Phase 4) runs the AI-formulated model and parameter bounds within the plan of the solver engine in `odeBLP_MAIN.py`, which uses a predefined cost function and the Differential Evolution (DE) algorithm. The default cost function used by the agent is the root mean square logarithmic error (RMSLE) (see Methods section for formulation); however, users also have the option of specifying that the agent use the root mean square error for all variables or users can define their own cost function within `odeBLP_MAIN.py`. The general solver `odeBLP_MAIN.py` utilizes the DIfferential Evolution algorithm^22^ as this algorithm has been shown to perform the most efficiently^16^. The next phase (Phase 5) presents the fitted model from Phase 4 to the user with suggestions on improvements that could be made to the system of equations, parameters, and/or parameter search bounds if the agent determines that the fitted trajectories miss the extracted kinetic signatures from Phase 1, otherwise the agent suggests terminating the model refinement process if, based on the number of agent-identified kinetic features identified in Phase 1 the proposed model captures, it decides the kinetics match. The user also has the option to provide specific input on which variables and where kinetics may not be matched by the final fitted model. Once the user accepts the mechanistic model, the final phase (Phase 6) is implemented independently by the AI, and both a summary report and final validation check is presented to the user.

### Formal Plan Development

Our plan addresses key issues that present themselves under standard, iterative prompt refinement: the lack of Claude Code’s ability to accurately assess model fits in a qualitative manner, the lack of correction to model fits after explicitly and repeatedly pointing out extreme deviations of fits from the data, and context drift. These issues are addressed by the following scaffolding and results in Table 1.

**Table 1.** Summary of scaffolding and outputs generated when running the mechanistic model development plan plan.

| **Output** | **Purpose** |
|---|---|
| **Scaffolding** |  |
| MECHANISTIC_MODELING_PROTOCOL.md | Provides exact instructions and rules Claude Code must follow for each phase when implementing the plan |
| mech_eda.py | Provides statistical summary of the data, pulls data trajec-tories, and contains plotting instructions for outputs |
| mech_library.py | Library of canonical ODE building blocks |
| mech_model.py | Builds the model, writes ODE_SYSTEM.py, and en-forces connectivity rules |
| mech_fit.py | Fits the model built by mech_model.py using the plan in odeBLP_MAIN.py |
| audit_log.py | Builds and records cumulative log of decisions made and justification of every term included in the model |
| run_protocol.py | Runs entire plan and calls all scripts where appropriate for each phase |
| RUN_PLAN_TEMPLATE.md | Contains the template and rules for writing RUN_PLAN.md |
| **Results** |  |
| ODE_SYSTEM.py | Final system of ODEs |
| fitted_params.npy | Final vector of estimated parameters |
| audit_log.json | Cumulative log of decisions made and justification of every term included in the model |
| RUN_PLAN.md | Maintains session context and records both what has been done and what phases still need to be completed while keeping domain context |
| summary.md | Formatted summary of final system of ODEs, parameters, terms, and corresponding justifications behind each deci-sion |
| EDA plots/reports | Outputs resulting from mech_eda.py, including trajec-tory plots, phase portraits, and per-state data signature reports |
| Fits, residuals, and cost history | Outputs resulting from mech_fit.py and DE_Results, including model fit overlays, recorded residuals, and cost history |

Table 1 provides a brief overview of each of the main components and outputs of the plan. To address inconsistent solver engine use and methodology by Claude Code, the plan was structured to utilize a general ODE solver framework as a hard requirement.

### Case Studies

We chose two testbed models to check the veracity and consistency of our structured plan and its implementation. The first testbed model was a cyclic, 3-predator Lotka-Volterra model^32^, and the second was a 7-metabolite glycolysis model following the system presented in Ruoff et al^6^. In total, three independent runs were conducted for both testbed models, with each independent run taking place on a different device. The first run was conducted via Claude Code in Windows PowerShell (WPS), the second run was conducted via the same Claude Code account in an Ubuntu (24.04) terminal on a separate device, and the final run was conducted via a different Claude Code account in a Linux Mint (22.3) terminal on a third device. As a measure of model accuracy, the root mean square error (RMSE) of both the vector fields and fitted trajectories were calculated. Specifically, for the vector field comparison analysis, we calculated

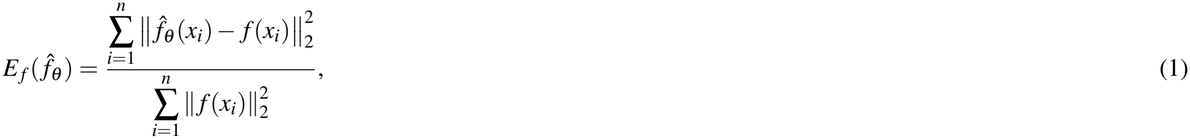

where 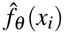 was the vector field from the estimated system of ODEs and *f* (*x*_*i*_) was the vector field from the ground-truth system of ODEs per Bhat et al^37^. Additionally, the fitted trajectory comparison analysis was calculated as

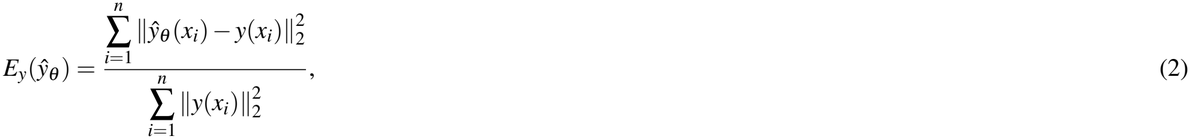

where *ŷ*_*θ*_ (*x*_*i*_) was the trajectory from the estimated ODE solution and *y*(*x*_*i*_) was the trajectory from the ground-truth solution.

### Lotka-Volterra Testbed Model

The first system we tested our plan on was a 3-predator Lotka-Volterra model. This small-scale system provided an interesting challenge for Claude Code to model due to the cyclic and oscillatory nature of the data. Upon initial prompting within the plan, several iterations failed to capture the dampening oscillations of the data when the only context provided was that the three species interacted in a predator-prey system; however, once it was included that all three species were predators, Claude Code was able to successfully reproduce the ground-truth model in every independent trial that followed. The ground-truth system is

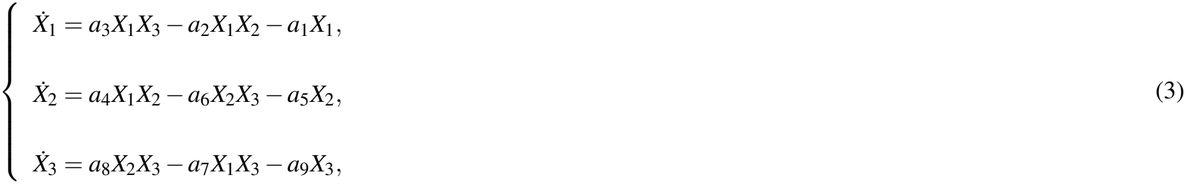

in which each species preys on one of the others and is preyed upon by the remaining one (*X*_2_ preys on *X*_1_, *X*_3_ on *X*_2_, and *X*_1_ on *X*_3_). In all three independent runs, the plan recovered exactly the cyclic structure: for each species, a bilinear gain from consuming prey, a bilinear loss to its predator, and a linear mortality term, with no spurious logistic, saturating (Holling-type), or intraguild terms. The runs differed only in parameterization, with Runs 1 and 2 writing each gain as the product of a conversion efficiency and the attack rate of the corresponding loss term (e.g., *e*_13_*a*_13_*X*_1_*X*_3_) versus Run 3, which used a single coefficient (*c*_13_*X*_1_*X*_3_). The two forms are algebraically equivalent, and the agent assigned the correct ecological meaning to every parameter in all three independent runs (full systems in Supplemental Material, S4.1).

Table S4 in the Supplemental Material (S4.1) shows the ground-truth parameter values alongside the corresponding, estimated parameter values for each independent run. Looking at the absolute percent error between the ground-truth parameters and the corresponding estimates from each independent run, estimates ranged from being within 0.640% to 40.1% off from the true parameter values.

Table 2 shows the errors between the vector fields and fitted trajectories of the estimated models and the ground-truth Lotka-Volterra model. While Model S6 has the smallest vector field error, Model S5 has the smallest fitted trajectory error; however, these minor differences can be attributed to the randomness introduced from population initialization, mutation, crossover, and selection within the DE algorithm. Across the board, all three independent trials successfully, from a qualitative standpoint, recreated the ground-truth model, as evidenced by equations holding the same form and parameters holding the same ecological meaning.

**Table 2.** Vector field and fitted trajectory errors between the estimated Lotka-Volterra models and the ground-truth model.

| Vector Field Error | Trajectory Error | Model |
|---|---|---|
| 4.903 × 10<sup>−4</sup> | 1.151 × 10<sup>−4</sup> | S5 |
| 3.752 × 10<sup>−4</sup> | 1.680 × 10<sup>−4</sup> | S6 |
| 5.853 × 10<sup>−4</sup> | 1.485 × 10<sup>−4</sup> | S7 |

### Glycolysis Testbed Model

To further validate the consistency of our plan and test how it performs on a larger, more complicated system, we moved to run the plan on a 7-metabolite glycolysis model. Of note, despite this system being larger and parameters being shared across more than one equation, Claude Code was able to reproduce the model in every independent trial in a single pass. The key piece of information included within the prompt was the fact that the system represented a glycolysis reaction, providing Claude Code with enough context to perform appropriate literature searches and identify the system.

Figure S7 shows the resulting systems derived by the structured plan from each independent trial in comparison to the ground-truth model. In this instance, no reparameterization was necessary as it was with the Lotka-Volterra model. Within the ground-truth glycolysis model, *S*_1_ is intracellular glucose, *S*_2_ is the triose-phosphate pool, *S*_3_ is 1,3-bisphosphoglycerate, *S*_4_ is the pyruvate and acetaldehyde pool, *S*_5_ is NADH concentration, *S*_6_ is ATP concentration, and *S*_7_ is an external binding agent^6^. In each trial, the meaning of each of the variables, despite not being explicitly included in the prompt, was derived. The ground-truth model is

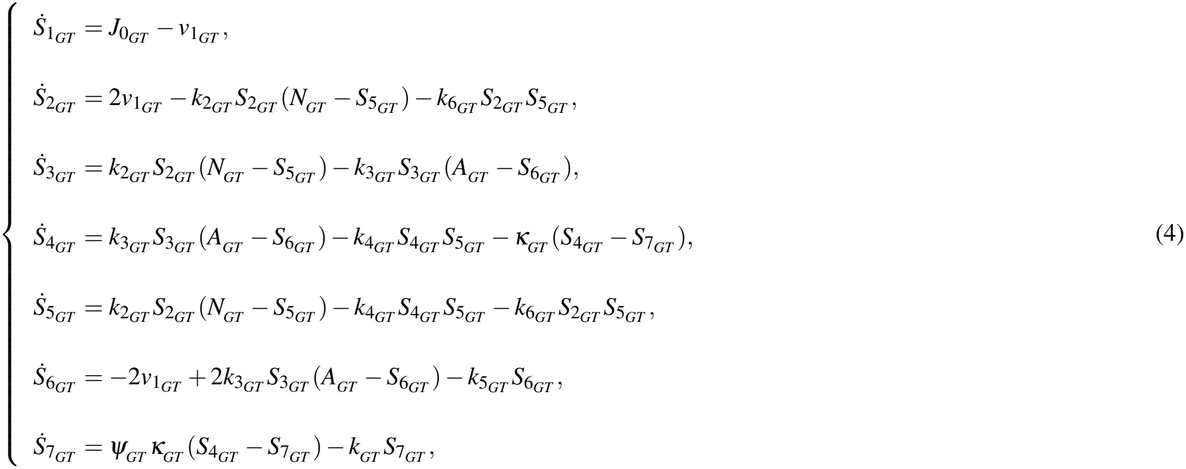

in which each metabolite describe the primary reactions of glycolysis in yeast. Similar to the Lotka-Volterra testbed model, all three independent runs of the structured plan recovered exactly the oscillatory structure of the system and, in each run, the agent correctly assigned the appropriate biochemical meaning to each parameter. Unlike the Lotka-Volterra testbed model, none of the runs included reparameterized terms (full systems in Supplemental Material, S4.2).

Supplemental Material contains Table S5, which shows each estimated parameter from every trial alongside its corresponding ground-truth value. From the table, it can be seen that the absolute percent error between the estimates and their corresponding ground-truth values ranged from being 0.476% to 74.96% off from their true parameter values.

Table 3 shows the errors between the vector fields and fitted trajectories of the estimated models and the ground-truth glycolysis model. Unlike with the Lotka-Volterra ground-truth model, Model S10 had the smallest error for both the vector field and the fitted trajectory error; however, as with the previous simulation, the difference in estimated model accuracy stem from population initialization, mutation, crossover, and selection within the DE algorithm. There was an additional source of variability not seen in the Lotka-Volterra models, and that source had to do with the initial conditions of each variable. Across each trial, the initial conditions were all slightly slightly different by a few decimal places. Qualitatively, the forms, variable meaning, and parameter meaning of the estimated models match the ground-truth model.

**Table 3.** Vector field and fitted trajectory errors between the estimated glycolysis models and the ground-truth model.

| Vector Field Error | Trajectory Error | Model |
|---|---|---|
| 1.668 × 10<sup>−2</sup> | 1.388 × 10<sup>−2</sup> | S8 |
| 1.579 × 10<sup>−2</sup> | 1.611 × 10<sup>−3</sup> | S9 |
| 1.422 × 10<sup>−2</sup> | 8.911 × 10<sup>−4</sup> | S10 |

### Qualitative Signature-Guided Modeling: Influenza Infection

In order to test how our structured plan performs on raw, experimental data where the ground-truth model is unknown, we ran the protocol on mouse influenza infection data from Jhutty et al^33^. This dataset included state variables for viral load [NP copies/50 ng RNA], alveolar macrophages [cells/lung], neutrophils [cells/lung], natural killer cells [cells/lung], CD4+ T cells [cells/lung], CD8+ T cells [cells/lung], IFN-*β* [pg/ml], IFN-*γ* [pg/ml], TNF-*α* [pg/ml], MCP-1 [pg/ml], GM-CSF [pg/ml], IL-10 [pg/ml] IL-1*α* [pg/ml], IL-1*β* [pg/ml], IL-6 [pg/ml], IL-12p70 [pg/ml], IL-17a [pg/ml], IL-23 [pg/ml], and IL-27 [pg/ml]. In addition to the 19 measured state variables, the agent was instructed to include two latent variables: uninfected cells and infected cells. Beyond the inclusion of uninfected and infected cells, the agent was further instructed to include a structural constraint on the two latent variables such that the number of infected cells could never exceed 20% of uninfected cells in order to promote biological accuracy and relevancy. Figure 5 shows the fitted trajectories resulting from the mechanistic model developed by the agent using the plan.

**Figure 5.**
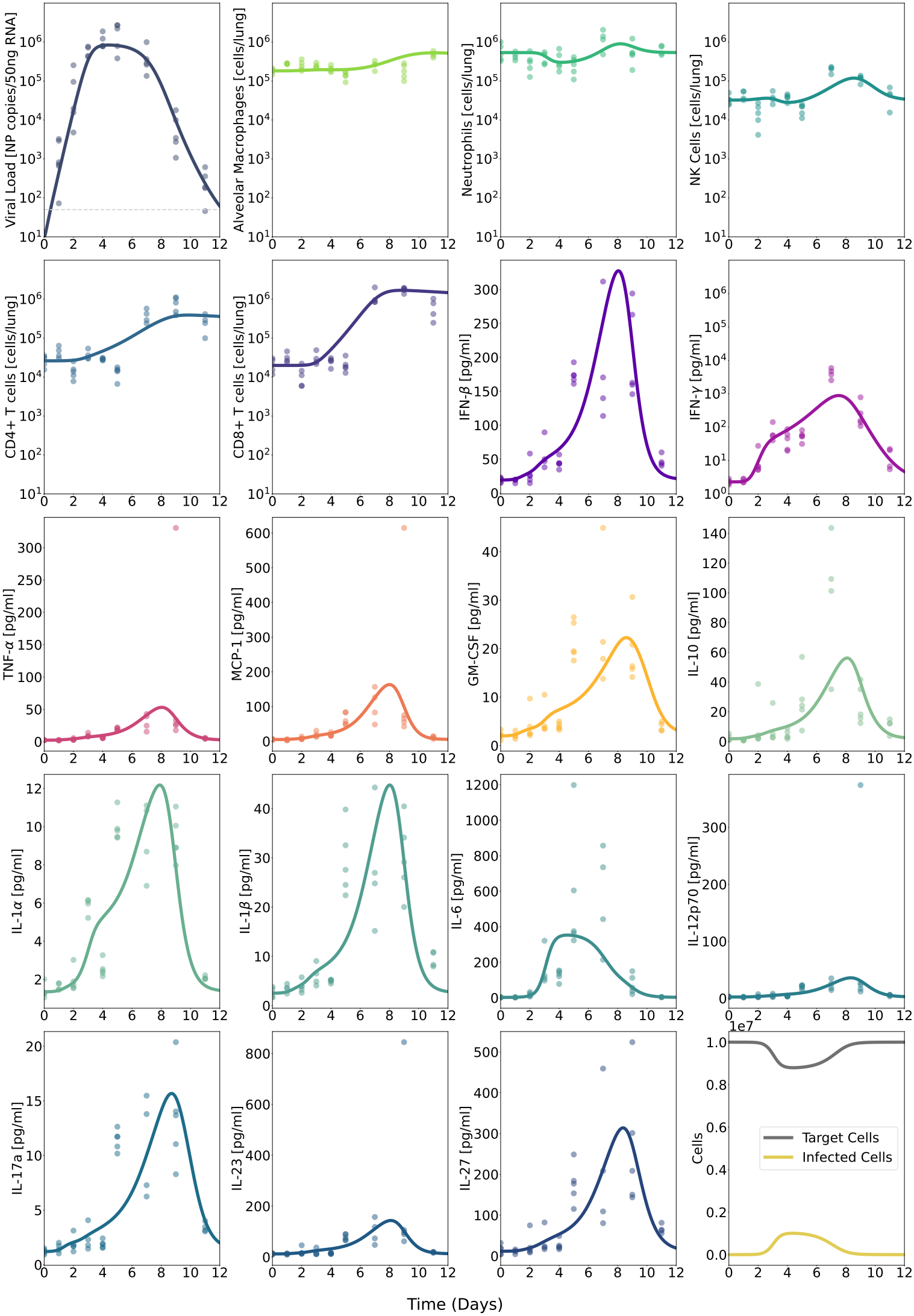
Fitted trajectories for influenza infection model. Virus, innate immune cell, adaptive immune cell, and cytokine dynamics in mice infected with influenza. Dynamics were modeled under the system developed by the agent using the structured plan (Supplemental Material, S4.3). The dashed line (light gray) represents the limit of detection of influenza virus in the host.

Of note with the influenza infection model case study is the use of the kinetic signatures identified in Phase 1 of the plan (recall Figure 2) by the agent to assess the accuracy of the fit to the data. These kinetics were all identified numerically from the data; however, they represent qualitative aspects of the data: onset, peak timing and height, trough timing and depth, and overall trajectory shape (plateaus, sharp rises or drops that plateau, etc). Thus, these numerically identified dynamics represent qualitative signatures of the data. Instead of relying upon the minimization of the cost function, which numerically showed a better fit was achieved in earlier cycles, but visually indicated a poor fit to the user, the agent relied on these qualitative signatures to guide model improvement. It was these qualitative signatures that were key to the agent being able to determine when changes to the proposed system of ODEs should be presented to the user. This way of assessing fit accuracy by the agent also provided a quantitative measure of accuracy for the user as there was no ground-truth model to compare the proposed model to. Within the data, the agent identified a total of seven unique qualitative signatures (see first column of Table 4 for descriptions) across all 19 variables. Each variable had multiple qualitative signatures, and among the seven unique signatures, there were a total of 99 signatures identified in the data. The final model proposed by the agent and accepted by the user captured 72 of the 99 agent derived qualitative signatures.

**Table 4.** Agent-determined kinetic signatures the proposed model must reproduce to successfully match the dynamics of the data. The signature describes the pattern in the data that the fitted trajectory must generate within the specified criteria to successfully reproduce the feature. The final column shows how many qualitative signatures were reproduced out of all Phase 1 signatures. The Shape signature had no numerical criteria and was assessed using four shape categories hard-coded in `mech_eda.py`, meaning for a “success” to occur, the fitted trajectory must be in the same shape category as the observed data. **Baseline is the mean of each state variable at Day 0 (mean of data on the log_10_ scale). **The gate value for each state variable at every time *t* is the square root of the sum of the standard deviation of the data (log_10_ scale) at time *t* squared and the standard deviation of the data at baseline squared. **Significant rise or dip is defined as any value greater than max(gate, 0.15) units (log_10_ scale).

| **Qualitative Signatures** | **Criteria** | **Passed** |
|---|---|---|
| Highest point minus baseline (net rise, log<sub>10</sub> scale) | Within 0.5 units (log<sub>10</sub> scale) of observed data | 18/19 |
| Day of highest point (peak day) | Within 1.5 days | 10/18 |
| First day curve rises above baseline by more than the gate (onset day) | Within 1.5 days | 11/18 |
| Last timepoint minus baseline (log<sub>10</sub> scale) | Within 0.5 units (log<sub>10</sub> scale) of observed data | 19/19 |
| Shape<br>(Significant rise and return to baseline within max(gate, 0.3) units (log<sub>10</sub> scale);<br>Significant rise with no return to baseline;<br>Significant dip with no return to baseline or higher;<br>No significant rise or dip greater than or less than the gate) | Labels must match exactly | 10/19 |
| Day of lowest point (trough day) | Within 1.5 days | 1/3 |
| Baseline minus lowest point (depth of dip, log<sub>10</sub> scale) | Within 0.5 units (log<sub>10</sub> scale) of observed data | 3/3 |

This, in conjunction with the agent adhering to the plan and formulating a fully-connected system that maintains biological accuracy, demonstrates the utility and efficiency of using agentic AI to develop complex mechanistic models. Additionally, once the plan was completed and implemented, the development of this system took under 2 weeks with multiple refinement rounds, thus highlighting the accelerated workflow and complex mechanistic model development afforded through the use of agentic AI. The complete system, parameter estimates, parameter search bounds, and biological meaning behind each parameter can be found in the Supplemental Material (S4.3).

## Discussion

In this work, we present a structured plan to develop complex, mechanistic models using agentic AI, specifically utilizing Anthropic’s Claude Code to build and develop this plan. We build on previous work where researchers heuristically built models following a general process^34–36^, with our work utilizing a structured plan outlining each step in the model development process. Similar to the process outlined by Nguyen and Hernandez-Vargas^36^, we specifically instruct the agent on which cost function and which optimization algorithm to use. There were several hard requirements that the agent needed to obey under the plan. The first was that, structurally, the mechanistic model being built could have no sinks. That is, the system of ODEs needed to be fully connected. There could be no variables where there wasn’t at least one input from a source other than itself. In early plan iterations, Claude Code ensured the “no sink” rule was met by including latent variables; however, this was done without consulting the user. The need to ensure domain accuracy and relevancy was also included in the plan via explicit instructions to do web-based academic literature searches spanning papers ranging from theoretical mathematical modeling papers to experimental papers. We applied our structured plan to two known, testbed models: a cyclic, 3-species Lotka-Volterra model and a 7-metabolite glycolysis model. For both testbed models, using the plan, the agent was able to successfully derive the correct mathematical structure of each system, identify and estimate each parameter within 0.476% to 74.96% off from the true parameter values, and provide definitions for each variable and parameter that accurately corresponded to the ground-truth definitions. As another, real-world example of applying our plan to experimental, rather than simulated, data, we implemented our plan on data coming from mouse infection experiments where mice were infected with sublethal influenza. The result was a fully connected, 21-compartment mechanistic model which captured the dynamics of the virus and corresponding immune response, including both the innate and adaptive immune responses, with 72 out of 99 agent-identified qualitative signatures being reproduced.

Given the extensive time requirement and complexity involved in developing an immunologically relevant and interpretable mechanistic model, we sought to test the capabilities of Claude Code in speeding up this development process while still delivering a coherent and biologically sound model. At the beginning of this process, we started with influenza infection data originating from Jhutty et al^33^. Throughout the initial structured plan development, there were three major shifts. When providing a minimalistic prompt only specifying to build a mathematical model using the provided data with an earlier version of Claude Code (Sonnet 4.8 Pro), the initial direction of model development skewed to be more statistical in nature, with the first of the statistical models being a phenomenological model and the second being an ordinary least squares regression model (see Supplemental Material, S1). The next shift, upon prompt refinement, represented a small mechanistic model where only nine out of nineteen variables were selected to build the model. The final shift, upon further refinement, resulted in a fully-connected, 21-compartment mechanistic immunological model, thus demonstrating Claude Code’s ability to cohesively integrate biological reasoning and literature across domains to develop plausible models. Throughout this process, it took multiple rounds of prompting with explicit observations on which timepoints variable fits grossly missed, indicating Claude Code’s lack of an ability to assess exploratory trajectories from a statistical summary of the data and compare the fitted ODE trajectories to assess accuracy. There was also a continual need to remind Claude Code that the system of ODEs needed to be fully connected (i.e., no sinks). These consistent issues and the unknown nature of the true system of ODEs quickly brought to light the need for a directed plan with hard-coded instructions Claude Code wouldn’t be able to deviate from or, as time progressed, lose key goal context over the course of a user session.

During the initial stages of plan development, vague instructions resulted in Claude Code keeping the proposed models as simple as possible, with the first models being a phenomenological model and ordinary least squares regression model (see Supplemental Material, S1). It became clear that, as prompts included more details, Claude Code performed more efficiently in meeting the end goal. Once the formalized plan was developed, the more details about the data provided to Claude Code, the less that user input was required during the refinement phase (Phase 5) of the plan. In fact, during the reconstruction of the Lotka-Volterra and glycolysis models with the final plan, Claude Code reached the final model during the first pass through the plan, and no further refinement or input by the user was required; however, for the Lotka-Volterra model, this achievement only occurred after it was specified in the prompt that all three species being modeled were predators. Without this information, Claude Code regularly included logistic, Holling, and intraguild-predation terms that the ground-truth model did not contain. For the glycolysis model, Claude Code recognized the system as having been published by Wolf and Heinrich^5^. Both the Lotka-Volterra model and glycolysis model reconstruction demonstrate the wide versatility of agentic AI in mechanistic model development, with our structured plan directing both the derivation of a model (Lotka-Volterra) and the recall of a previously established model (glycolysis).

In the case of the influenza infection model, a unique feature of our structured plan presented itself that wasn’t obvious from the results of the Lotka-Volterra and glycolysis models. As part of the plan, Phase 1 instructs the agent to analyze the data to pull the kinetic signatures of each variable, and in Phase 5, the agent checks that the fitted trajectories reproduce those signatures before proposing whether or not to make any changes to the estimated model. For both testbed models, each respective `summary.md` file establishes that all Phase 1 signatures identified were subsequently reproduced by the fitted trajectories of the proposed models. As such, the agent had no need to rely on any qualitative signatures to improve model development and modification. In the influenza infection model, as the agent cycled through different iterations of the model, the determination on which changes it proposed making was heavily impacted by the qualitative signatures identified in Table 4. This reliance on qualitative signatures, rather than a traditional minimzation of a cost function, for establishing how close to some unknown ground-truth model a proposed system is demonstrates the ability of agentic AI to assess model fit in a qualitative rather than strictly quantitative manner.

When implementing the plan on the influenza infection data, including what each variable was and what biological constraints needed to be in place also aided model development, resulting in 73 out of 99 qualitative features being reproduced during the initial pass; however, despite the initial run reproducing more of the qualitative signatures than the final, accepted refinement pass, our visual inspection of the fitted trajectories showed extreme vertical peaks on day 0 for several variables, as well as major missed kinetic features, including flat trajectories and late peaks. Unfortunately, due to the way the plan is written, fitted trajectories from previous passes are not saved, nor are the models saved. Instead, `audit_log.json` records what terms were changed, removed, added, etc. and why rather than recording the entire system of equations. While a visual inspection of the fitted results showed some sharp, vertical climbs on day 0 for some variables, it was the fact that the latent variable Target Cells kept growing and exceeded the initial conditions, thus resulting in almost no infected cells that was the deciding factor for continuing on a refinement pass.

Despite the refinement suggestions being all literature based on Claude’s part, it still remained the user’s decision to accept the suggestion or make a different decision based off their own domain knowledge. Additionally, the decision to make further refinements or accept a fit as presented, be it from ground-truth simulations or the case study, rests solely on user’s judgment from a visual check of the fit presented in the outputs and from the proposed edits suggested by Claude Code. During the fitting process for the influenza infection model, the user’s decision to reject additional latent variables proposed by the agent resulted in the agent recognizing its assessment and diagnosis of the problem and potential solution was wrong. This highlights that user domain knowledge is essential to properly guide and direct Claude Code in developing these complex mechanistic models. With the rapid advancement of AI, there could come a time when a user’s knowledge is no longer required to direct or monitor the development of mechanistic models by AI; however, AI has not yet reached that level of independence to accurately judge trajectory fit, especially where raw, experimental data rather than simulated data is concerned.

While this work demonstrates the rapid advancements agentic AI has made in concerning mechanistic model development, there are still limitations both induced by Claude Code directly and not addressed by our plan. Despite multiple attempts at reframing the prompt for running the influenza infection data, including specifying that the data was from a published, retrospective experimental study with nonlethal influenza infection, Claude Code’s safeguard flags were always triggered under Opus 5.5. As such, Claude Code always reverted to Opus 5 to run any iteration and refinement pass of the influenza infection model. This limitation presents as one beyond the scope of this paper. Another limitation of our structured plan is that, for the glycolysis model, the agent recognized the model before implementing the plan and ran simulations to verify that the data was consistent with the model before any of the signature extraction or model scaffolding was built. Thus, further exploration of how our plan handles model discovery or recall from published models is needed.

## Methods

### Simulated Data

All simulated data used in this study originated from the referenced paper^32^. The Lotka-Volterra data was simulated according to the testbed model 3 and using the ground-truth parameters listed in Table S4, with five replicates per timepoint (taken every five days) being generated. For the simulated glycolysis data, five replicates every timepoint (taken every 0.5 minutes) were generated according to the testbed model 4 and using the ground-truth parameters listed in Table S5. For each set of replicates, multiplicative log-normal noise was applied with a standard deviation of 0.05 for the Lotka-Volterra data and 0.1 for the glycolysis data being used so that the median of the synthetic values was equal to the ground-truth measurement.

### Experimental Data

All experimental data used in this study originated from the referenced paper^33^. To obtain the experiemental data, female C57BL/6JOlaHsd mice (10-12 weeks) were intranasally infected with a sublethal dose (0.31 TCID_50_ diluted with 25*μ*L of PBS) of influenza virus A/Puerto Rico/8/34, H1N1. Leukocyte measurements were obtained from lung tissue, whereas viral load and cytokine measurements were obtained from the blood. To collect samples, mice were sacrificed on days 0 (PBS control), 1, 2, 3, 4, 5, 7, 9, and 11 postinfection.

### Experimental Data Processing

Entries for IL-10, IL-27, and IL-17a contained instances of detectability limits, and to denote this, original data files used “< [value]” to label such entries. In the final cleaning process, these entries were replaced with the listed value and “<“ was removed. Additionally, in order to reflect accurate biological clearance of viral load when fitting trajectories, synthetic data was manually added for viral load, where 5 samples were added to day 13 with viral load set to 0 NP copies/50ng RNA, and all remaining variable entries were entered as being NA.

### Plan Scaffolding

#### MECHANISTIC_MODELING_PROTOCOL.md

This markdown file contains the list of all scaffolding and output files, all phases, and a summary of the decision rules. The purpose of this file is to specify which component of the scaffolding does what, the order in which each component does what, and the procedural command that runs the component. Additionally, this component of the plan remains dataset-independent.

#### mech_eda.py

This python file is run during Phase 0, and is responsible for the exploratory analysis and kinetic signature extraction. It identifies all data file(s), infers which columns are variables and which are the time column(s), identifies replicates in the data, calculates summary statistics for each timepoint, and writes the results from each task into a JSON file. The functions within `mech_eda.py` remain dataset-independent.

#### mech_library.py

This python file houses generalized canonical ODE terms, along with data signature descriptions describing the kinetics typically observed with that particular term. When building the model, the signatures pulled from the data from `mech_eda.py` are used to reference `mech_library.py` and pull specific entries to match the specified kinetics. This is another file that remains dataset-independent; however, users have the option to add more terms to the library that can be referenced and used.

#### mech_model.py

This python file builds the mechanistic model on a term-by-term basis using the data signatures extracted from `mech_eda.py` and the library terms housed in `mech_library.py`. The function to check that the system is fully connected and ensure the “no sinks” requirement is met is also contained within this script. The constructed model is then written to `ODE_SYSTEM.py`; and initial conditions, variable order, parameter order, parameter bound search scale, and error types are sent to the JSON audit log.

#### mech_fit.py

This python script is responsible for pulling the ODE model from `ODE_SYSTEM.py`, taking the metadata pulled from `mech_model.py`, and wrapping everything together to run within the solver engine, `odeBLP_MAIN.py`. Unless specified otherwise by the user, this script ensures only half of the CPU cores available on the user’s device are used. The imported model from `ODE_SYSTEM.py` is run through `DE_Generalized`, and upon convergence (default is CHECK CODE) or maxiter (default is CHECK CODE) being reached, the results are run through `DE_Results`. Users can direct Claude Code to change the criteria for convergence or maxiter. After working through and finalizing the model in Phase 5, the estimated parameters, total and individual RMSLE’s, and list of variable kinetics that weren’t matched are recorded and returned to the user.

#### audit_log.py

This python script is responsible for ensuring every decision and its justification, including citations and agent reasoning, are recorded, as well as recording each state variable’s data signature, system connectivity, and parameter search bounds and scales. For every refinement pass, the results, decisions, justifications, and changes are added to the log, and the log provides a constant record the user can refer back to and use to direct the agent to return to a previous iteration of the model. Everything is recorded within `audit_log.json`, and from `audit_log.json`, `summary.md` is produced.

#### run_protocol.py

This python script runs the entire plan from Phase 0 to Phase 6. It finds the data files specified by the user within the working directory and directs the agent to utilize `timeseries_pull` and `observedData_pull` to obtain the time and state variables. The script then runs Phases 0-4 while maintaining the domain and context specified by the user within §1 of the plan, and depending on the decision to either refine or terminate the fit in Phase 5, the script either reinitializes Phases 2-4, or it initializes Phase 6.

#### RUN_PLAN_TEMPLATE.md

This markdown file provides instructions for generating the inner plan, `RUN_PLAN.md`, that directs the agent to refer back to `Mechanistic_Model_Development_Plan.md`, as well as record what is being modeled, where at in the mechanistic model development process the agent is at, and what remains to be done for developing and fitting the model. This file provides the scaffolding context, rules, and template for the agent to write and maintain `RUN_PLAN.md`, but is, itself, never modified or changed.

### Plan Phases

#### Phase 0

The initial phase of the plan reads through the data file(s) and, using `timeseries_pull` and `observedData_pull`, each variable and corresponding time column are assembled and ordered after Claude has inferred which column(s) are the variables of interest and which are the time columns. During this process, Claude Code also concludes what the units/scales are, as well as whether there are repeated observations per timepoint. This phase also takes into account information provided by the user concerning possible latent variables, and, if the user left the decision concerning latent variables blank, suggested latent variable(s) are proposed should literature, reasoning, and/or the data suggest there is a hidden driver. Lastly, following `RUN_PLAN_TEMPLATE.md`, `RUN_PLAN.md` is written and all context concerning the data structure, domain, latent variables, and any additional information provided by the user in §1A of `Mechanistic_Model_Development_Plan.md`.

#### Phase 1

The next phase of the plan initiates an exploratory analysis of the data, compiling summary statistics (mean, standard deviation, coefficient of variation, and median) for each observation at each timepoint, as well as potting the central-tendency trajectory of each variable. Using the central-tendency trajectory, Claude Code maps out key dynamical signatures in the data, and uses those signatures to direct the terms selected when building the model.

#### Phase 2

The following phase of the plan is responsible for constructing the system of ODEs on a term-by-term basis using `mech_library.py` and `mech_model.py`. For each term included in the system, this phase directs Claude Code to record the motivating dynamical signature from Phase 1 that influenced the term inclusion, an explanation of what each term represents in the context of the domain, an inclusion of any literature or reasoning to support the mechanism the term is supposed to represent, as well as record any mechanistic forms that could alternatively model the dynamics seen and why that alternative form was not chosen. This phase also ensures that the inclusion of any terms results in a fully-connected system, that data kinetics, not just literature justification, direct model development, and that any proposed equation terms are not outright rejected on the grounds there is not literature-based evidence supporting its inclusion.

#### Phase 3

The subsequent phase of the plan is responsible for assembling the system of ODEs from `mech_model.py` to `ODE_SYSTEM.py`, as well as recording the fit settings (error types, parameter search scale), parameter bounds and justification, and initial conditions in `audit_log.json`. Within `ODE_SYSTEM.py`, the observed variable and parameter order are specified, and that order is carried through to the fitting engine (`DE_Generalized`).

#### Phase 4

The next phase runs the fitting protocol, `mech_fit.py`, which specifies to use `DE_Generalized` as the fitting engine, along with passing the metadata recorded in the JSON audit log in Phase 3 through. This phase also specifies that the resulting fit be passed through `DE_Results` for analysis to assess which kinetics the fit(s) aren’t capturing. This is also the step where Claude Code, unless overwritten by the user in §1A, determines the number of cores available on the user’s PC and ensures only half are used in the fitting process.

#### Phase 5

The second to last phase is the first user-gated phase of the plan. This phase initiates and implements any refinements specified by the user or any suggested refinements recommended by Claude Code and accepted by the user. Any refinements made to the system of ODEs specifically target missed kinetics within the system, with data dynamics providing the primary source of information on what term to modify, replace, or add, followed by literature-based searches to guide and supplement the dynamical information.

#### Phase 6

The final phase runs a validation check on the final model accepted from Phase 5 to ensure the fitted trajectories match the kinetics Phase 5 concluded the model hit. This phase also runs the final model past the timepoints in the data to visualize long-term behaviour of the system, as well as makes a note of limitations of the model when there are kinetics it couldn’t reproduce. Once completed, `summary.md` is produced as a final report containing the final system of ODE equations, initial conditions used, per-term justification, final parameter estimates and meaning, and supporting literature citations.

### Plan Outputs

#### ODE_SYSTEM.py

This python file houses the system of ODEs that are run by `DE_Generalized` during the fitting process. In addition to the system of ODEs, the state order, with latent variables being listed last, and parameter order are included in header comments. With each parameter, a short comment is included describing what the parameter represents.

#### fitted_params.npy

This file contains the final, estimated parameter values resulting from the fit generated by `DE_Generalized`. The order of the parameter estimates matches the parameter order listed in the header comments within `ODE_SYSTEM.py`, and all estimates are listed in their natural, untransformed scale (i,e,, none of the estimates are in on the logarithmic-scale).

#### audit_log.json

This JSON file is written from `audit_log.py`, and is a record of why each equation in the system of ODEs has the form and terms it does. The log is a record the agent can regularly refer back to during each refinement pass in order to determine what terms have already been used and why so that the agent doesn’t work in a cycle proposing terms and adjustments that have already been made, but didn’t achieve the fit wanted by the user.

#### RUN_PLAN.md

This markdown file is generated from `RUN_PLAN_TEMPLATE.md`, and it provides a constant record of the domain, data, and goal context for the agent to refer to before beginning a run or refinement. A record of where in the run the agent is at, what still needs to be done, and the reasons behind doing what still needs to be done are included within this file.

#### summary.md

This markdown file is generated from `audit_log.py`, and contains a summary of the final mechanistic model generated by the agent. All equations in the system are formatted LaTeX. The justification behind every equation term, be it from literature citations or reasoned by the agent, is included in a table. If any terms or interactions were investigated, but ultimately rejected by the agent, a brief explanation as to why the agent rejected a term is included. All parameter estimates, parameter meaning, parameter bounds and search scale, and any units for the parameters are summarized in a separate table, along with the justification (literature, reasoned by the agent, or derived from the data).

#### EDA plots and signature report

The exploratory data analysis (EDA) plots and signature report are generated from `mech_eda.py` and include the plotted mean trajectories for each state variable, plotted pairwise phase portraits for each state variable, and the mean, standard deviation, and coefficient of variation for every timepoint and variable. The signature report is developed from the per-timepoint mean and SD of every variable, and it is read by the agent to guide term selection and verify that the model fit reproduces the kinetics.

#### Fits, residuals, and cost history

Fit overlays are generated from the results of `mech_fit.py` at the end of every Phase 4 pass and presented to the user during Phase 5. For each predicted output from the fitted trajectory at every measured timepoint and state variable, the residual between the prediction and the mean of the observed data is recorded in order to provide another metric for determining which state variable equations are or are not matching the kinetics. Similar to the fit overlays, the cost history is plotted at the end of every Phase 4 pass from `DE_Generalized` and is made available during Phase 5.

### Plan Solver Engine

#### odeBLP_MAIN.py

The generalized ODE solver. Several functions are contained within `odeBLP_MAIN.py` that the agent is instructed to use when implementing the plan. Those functions include `timeseries_pull`, `observedData_pull`, `CostFunction`, `DE_Generalized`, and `DE_Results`.

#### timeseries_pull

This function pulls all individual timepoints and each unique timepoint into returns them as two lists of vectors: `sampleTimes` and `uniqueTimes`. The only two inputs into this function are the dataframe and a list containing the name(s) of the time variable columns. The order in which the sample and unique timepoint vector(s) in each list is returned matches the order the time column name(s) were entered.

#### observedData_pull

This function pulls all individual state variable observations and returns them as a list of vectors. The only two inputs into this function are the dataframe containing the state variable(s) and a list containing the name(s) of the variables. The order in which the vector(s) in the list is returned matches the order the state variable name(s) were entered.

#### CostFunction

This function provides the cost function that Differential Evolution minimizes during the fitting process when `DE_Generalized` runs. There are two cost function options users can decide to use: root mean square error (RMSE), where

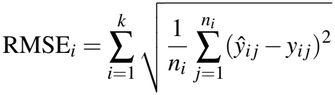

and root mean square logarithmic error (RMSLE), where

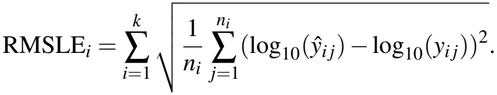

In both error equations, there are a total of *k* state variables, each state variable *j* has a sample size of *n*_*i*_, and *ŷ*_*i j*_ and *y*_*i j*_ represent the predicted and observed state variable values, respectively. Within the plan, users can specify that all state variables and parameters be on a linear scale or logarithmic scale. The default error is RMSLE. The way `CostFunction` is written is such that users have the option to manually define a new function for computing the error between the observed and predicted data values. The default cost function used is RMSLE.

#### DE_Generalized

This function runs the Differential Evolution optimization. The inputs required by this function include `ODE_SYSTEM.py`, the initial condition(s) for each state variable, the observed data vector(s), the sample time vector(s), the unique time vector(s), and the parameter search bounds established by the agent in Phase 3. Within this function, the optimizer calls on `CostFunction` internally to fill in the error to be minimized, and as the optimizer progress, the cost history is recorded and plotted for the user to assess. All outputs from the finished fit (parameter estimates, individual state variable errors, and the total error) are stored in a dictionary that is used to feed directly into `DE_Results`.

#### DE_Results

This function runs the results from `DE_Generalized` to produce the vector of fitted trajectory vectors for each state variable using the optimized parameters Differential Evolution settled on. All trajectory vectors, the simulated time grid used to calculate the fitted trajectories, and the parameter estimates are stored as a dictionary the agent calls on to plot and present to the user for assessment.

### Algorithm 1

Beyond user data file(s), the three files required to implement the plan are `Mechanistic_Model_Development_Plan`

`.md`, `RUN_PLAN_TEMPLATE.md`, and `odeBLP_MAIN.py`. Algorithm 1 presents the general implementation.

#### Algorithm 1

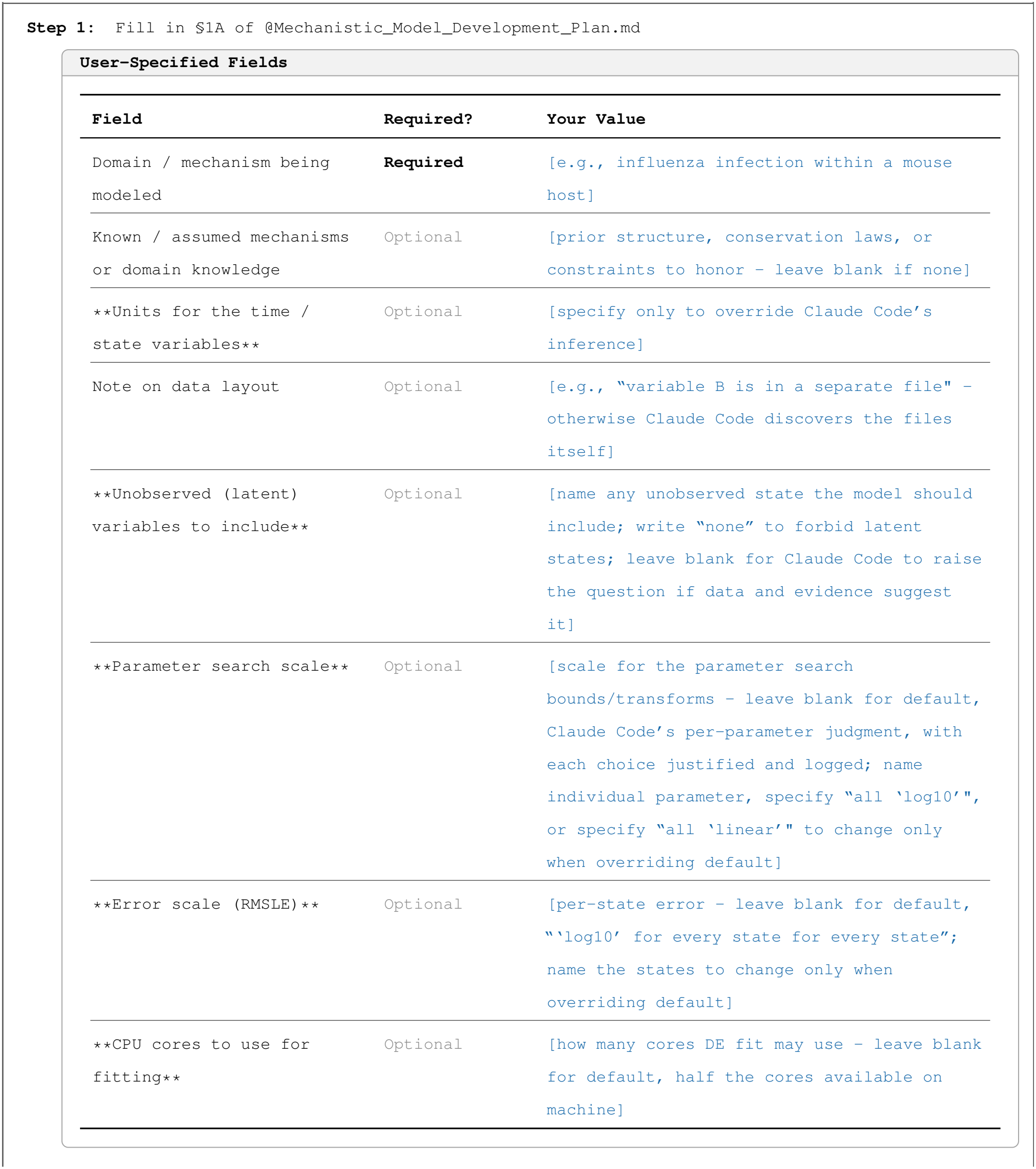
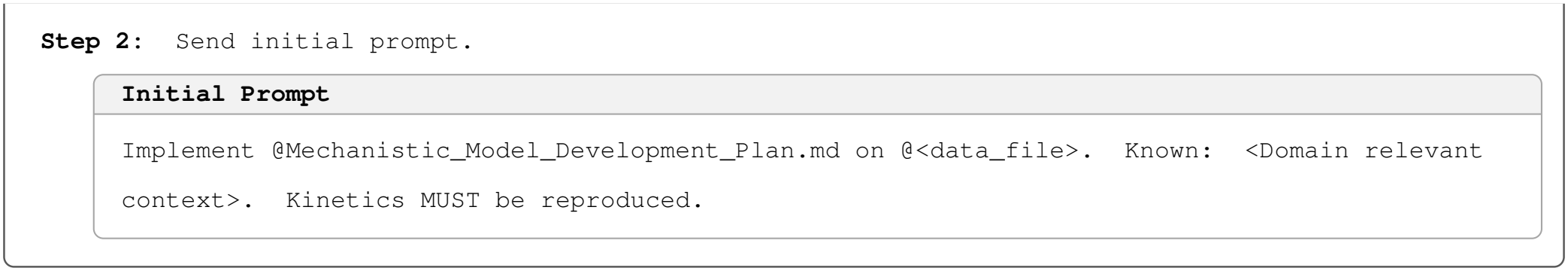

Any structural components, denoted **<Field>**, unless directly specified by the user, are inferred by Claude Code from the data file(s) within Algorithm 1. If a completely isolated environment is required, a fourth file, `isolated-claude-settings.json`, should also be included in the folder; however, the necessity for an isolated environment is mainly essential for running simulations where the data-generating systems are also included somewhere on the device in use in order to ensure Claude Code can’t escape the working environment and find the ground-truth model without deriving it using the plan.

### Devices

Independent plan runs on the testbed models were carried out on a 20-intel i7-CPU workstation with GeForce RTX 4060 GPU, Windows OS (Windows 11 Home) (WPS); 24-intel i7-CPU workstation, Linux Ubuntu (Ubuntu 24.04 base) (Ubuntu); and 20-intel i7-CPU workstation with RTX A2000 Nvidia GPU, Linux Mint (Ubuntu 22.04 base) (Mint).

### Claude AI

Plan was developed using Anthropic’s Claude Code, Opus 4.8 (initial concept development), 5 (concept refinement and initial plan development), and 5.5 (final plan development), Pro account.

## Acknowledgments

This material is based on work supported by the National Science Foundation under Grant DMS-2439054.

## Author contributions statement

E.A.H.-V. and H.N. conceived the experiment(s), H.N., R.B.-R., and E.A.H.-V. conducted the experiment(s), H.N. and E.A.H.-V. analyzed the results, H.N. wrote the draft. All authors reviewed the manuscript.

## Competing interests

The authors declare no competing interests.

## Notes

### Competing Interest Statement

The authors have declared no competing interest.

