## Supplemental for "A Structured Agentic AI Workflow for Mechanistic Model Discovery"

### Supplemental Material

#### S1 Statistical Model

The first of the statistical models was a phenomenological model:

$$\log_{10}(V(t)) = \log_{10}(A) + \alpha \ln(t) - \beta t, \tag{S1}$$

where $V(t)$ represents viral load, $A$ represents a scale parameter, $t$ is time (days postinfection), $\alpha$ is a growth term, and $\beta$ represents a decay term. In this particular model, Claude Code did not use any of the cytokine or immune cell populations as potential predictor variables. The second of the statistical models formulated by Claude Code was an ordinary least squares regression model:

$$\log_{10}(V) = \beta_0 + \beta_1 \ln(G) + \beta_2 \ln(L) + \beta_3 \ln(P) + \beta_4 \ln(A), \tag{S2}$$

where $V$ is virus, $G$ is IFN-$\gamma$, $L$ is IL-6, $P$ is IL-10, and $A$ is TNF-$\alpha$. While a Spearman correlation test was performed between each cytokine and $\log_{10}(V)$, that was not the only influencing factor in Claude's decision to select IFN-$\gamma$, IL-6, IL-10, and TNF-$\alpha$ as explanatory variables in Model S2. The selection criteria Claude used included taking into account those variables having the highest immunologically relevant functions, including antiviral, inflammatory, and anti-inflammatory properties, and the strongest correlation. In Model S2, IFN-$\gamma$ represented the arm of the immune system responsible for creating an antiviral state[38], and despite IFN-$\beta$ being one of the measured variables, since IFN-$\gamma$ had the highest negative correlation to viral load, it was chosen as one of the explanatory variables. For the inflammatory response, both IL-6 and TNF-$\alpha$ were chosen as the former provides an immunological bridge linking the arms of the innate and adaptive immune response[39] and the later being responsible for triggering apoptosis in infected cells. Lastly, for the anti-inflammatory response, IL-10 represented the only cytokine with anti-inflammatory properties. In order to prevent overfitting and reduce the incidence of multicollinearity among variables, only the four previously mentioned cytokines were included in the regression model.

| Parameter | Estimate | Model |
|:---:|---:|:---:|
| $A$ $[10^3]$ | 8.81 | S1 |
| $\alpha$ | 5.110 | S1 |
| $\beta$ | 1.255 | S1 |
| $\beta_0$ | 3.365 | S2 |
| $\beta_1$ | −0.069 | S2 |
| $\beta_2$ | 0.841 | S2 |
| $\beta_3$ | −0.257 | S2 |
| $\beta_4$ | −0.468 | S2 |

**Table S1.** Estimated parameter values for Model S1 and Model S2. For Model S1, the parameters include the scale parameter $A$, growth rate $\alpha$, and decay rate $\beta$. For Model S2, the estimated parameters are $\beta_0$, $\beta_1$, $\beta_2$, $\beta_3$, and $\beta_4$.

For both models, the estimated parameters in Table S1 came from code written by Claude and run in Python. The results of verifying Claude's models and parameter estimates can be seen in Figure S1.

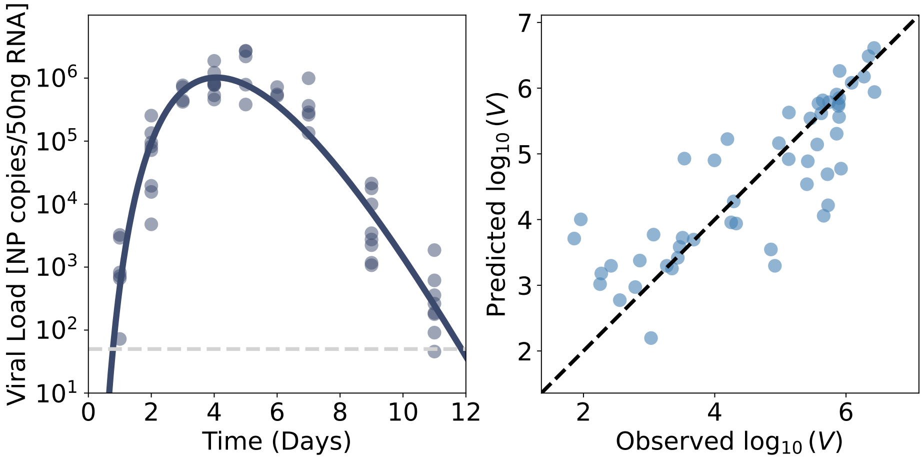


**Figure S1.** In panel (a), solid orange line represents fitted curve to Model S1. Dashed gray line indicates the limit of detection for virus within a host. Panel (b) is the plot of observed experimental data versus predicted values of viral load resulting from Model S2, where viral load is on the log-scale. Dashed black line represents the 1-1 line for observed viral load versus predicted viral load to demonstrate model accuracy.

In Figure S1(a), the phenomenological model proposed by Claude shows a strong fit to the viral load data, with a resulting $R^2$ value of 0.8951, indicating the model explained the majority of the variance seen in the viral load data; however, as with most statistical models, the parameters, despite representing scale, growth, and decay, lack biological meaning and fail to connect to any of the other immunological data. Figure S1(b) shows the predicted viral load versus the observed viral load plot, and it can be seen that the multiple regression fails to capture the same predictive accuracy as the phenomenological model ($R^2 = 0.691$). It should be noted that instead of modeling viral load over time, Model S2 models point-by-point, which fails to take into account how viral load may change over the course of time.

#### S2 Initial Mechanistic Model

Given that the initial prompt was interpreted to mean a statistical model, the prompt was reformulated to specify the creation of a mechanistic mathematical model. This refinement resulted in a 9-variable compartment system of ordinary differential equations which included arms of both the innate and adaptive immune system:

$$
\begin{cases}
\dot{V}(t) = p_v I - cV, \\
\dot{N}(t) = d_N N_0 - d_N N - \dfrac{r_N N V}{K_N + V} + \dfrac{r_{N,G} G}{K_{N,G} + G}, \\
\dot{NK}(t) = d_{NK} NK_0 - d_{NK} NK - \dfrac{r_{NKV} NKV}{K_{V,NK} + V} + \dfrac{r_{NKG} G}{K_{G,NK} + G}, \\
\dot{C}(t) = d_C C_0 - d_C C - \dfrac{d_{C,c} C K_{G,c}}{G + K_{G,c}} + \dfrac{r_C C G}{K_G + G} \max\left(0, 1 - \dfrac{C}{C_{\max}}\right), \\
\dot{F}(t) = d_F F_0 - d_F F + \alpha_F C + \alpha_{F,NK} NK + \dfrac{\alpha_{F,V} V}{K_{V,F} + V} + \alpha_{F,I} I, \\
\dot{G}(t) = d_G G_0 - d_G G + \alpha_{G,C} C + \alpha_{G,NK} NKI + \dfrac{\alpha_{G,V} V}{K_{G,V} + V} + \alpha_{G,NK2} NK, \\
\dot{L}(t) = L_0 + \dfrac{\alpha_L (M_0 + N) V}{K_V + V} - d_L L, \\
\dot{T}(t) = -\beta T V \left(\dfrac{1}{1 + \varphi_F F}\right), \\
\dot{I}(t) = \beta T V \left(\dfrac{1}{1 + \varphi_F F}\right) - \delta I - k_C C I - k_{NK} NKI,
\end{cases}
\tag{S3}
$$

where $V$ is viral load [NP copies/50ng RNA], $N$ is neutrophils [cells], $NK$ is natural killer cells [cells], $C$ is CD8+ T cells [cells], $F$ is IFN-$\beta$ [pg/mL], $G$ is IFN-$\gamma$ [pg/mL], $L$ is IL-6 [pg/mL], $T$ represents target cells (represented as a fraction), and $I$

is infected cells (fraction of cells). At this stage, Claude Code was not explicitly prompted to provide any immunological or biological foundation for each term in the system of equations.

| Parameter Estimate | Meaning | Parameter Estimate | Meaning |
| --- | --- | --- | --- |
| $\beta = 4.0757 \times 10^{-4}$ | Infection rate [$\text{copies}^{-1}$ $\text{day}^{-1}$] | $r_{NKV} = 0.79604$ | Virus-mediated NK cell depletion rate [$\text{day}^{-1}$] |
| $\delta = 2.0613 \times 10^{-3}$ | Infected-cell death rate [$\text{day}^{-1}$] | $K_{V,NK} = 411.71$ | Virus half-saturation (NK depletion) [copies] |
| $p_v = 8.7902 \times 10^{7}$ | Viral production rate [copies/day] | $r_{NKG} = 3.7903 \times 10^{7}$ | Maximum IFN-$\gamma$-mediated NK cell recruitment [cells/day] |
| $c = 28.014$ | Viral clearance rate [$\text{day}^{-1}$] | $K_{G,NK} = 1.5522 \times 10^{5}$ | IFN-$\gamma$ half-saturation (NK recruitment) [pg/ml] |
| $\varphi_F = 9.7567$ | IFN-$\beta$-mediated protection of target cells [$(\text{pg/ml})^{-1}$] | $d_C = 0.37617$ | CTL turnover rate [$\text{day}^{-1}$] |
| $k_C = 1.9642 \times 10^{-6}$ | CTL-mediated infected-cell killing [$\text{cell}^{-1}$ $\text{day}^{-1}$] | $d_{C,c} = 0.091817$ | IFN-$\gamma$-dependent CTL contraction rate [$\text{day}^{-1}$] |
| $k_{NK} = 2.0276 \times 10^{-12}$ | NK-mediated infected-cell killing [$\text{cell}^{-1}$ $\text{day}^{-1}$] | $K_{G,c} = 9.2324 \times 10^{4}$ | IFN-$\gamma$ half-saturation (CTL contraction) [pg/ml] |
| $\alpha_F = 1.6762 \times 10^{-6}$ | IFN-$\beta$ production by CTLs [pg/ml $\text{cell}^{-1}$ $\text{day}^{-1}$] | $r_C = 3.7989 \times 10^{7}$ | CTL expansion rate constant [$\text{day}^{-1}$] |
| $d_F = 0.58136$ | IFN-$\beta$ decay rate [$\text{day}^{-1}$] | $K_G = 1.0787 \times 10^{10}$ | IFN-$\gamma$ half-saturation (CTL expansion) [pg/ml] |
| $\alpha_{F,NK} = 7.4539 \times 10^{-6}$ | $C_{\max} = 1.7926 \times 10^{6}$ | CTL carrying capacity [cells] | |
| $\alpha_{F,V} = 85.941$ | Maximum virus-stimulated IFN-$\beta$ production [pg/ml $\text{day}^{-1}$] | $\alpha_{G,C} = 3.8368 \times 10^{-8}$ | IFN-$\gamma$ production by CTLs [pg/ml $\text{cell}^{-1}$ $\text{day}^{-1}$] |
| $K_{V,F} = 1.9628 \times 10^{4}$ | Virus half-saturation (IFN-$\beta$ production) [copies] | $\alpha_{G,NK} = 0.039116$ | IFN-$\gamma$ production by NK-infected cell interactions [pg/ml $\text{cell}^{-1}$ $\text{day}^{-1}$] |
| $\alpha_{F,I} = 5.4303 \times 10^{-4}$ | IFN-$\beta$ production by infected cells [pg/ml $\text{day}^{-1}$] | $d_G = 1.5129$ | IFN-$\gamma$ decay rate [$\text{day}^{-1}$] |
| $d_N = 4.7358$ | Neutrophil turnover rate [$\text{day}^{-1}$] | $\alpha_{G,V} = 5.3800$ | Maximum virus-stimulated IFN-$\gamma$ production [pg/ml $\text{day}^{-1}$] |
| $r_N = 4.8456$ | Virus-mediated neutrophil depletion rate [$\text{day}^{-1}$] | $K_{G,V} = 6.3060 \times 10^{6}$ | Virus half-saturation (IFN-$\gamma$ production) [copies] |
| $K_N = 1504.3$ | Virus half-saturation (neutrophil depletion) [copies] | $\alpha_{G,NK2} = 5.5555 \times 10^{-5}$ | Direct IFN-$\gamma$ production by NK cells [pg/ml $\text{cell}^{-1}$ $\text{day}^{-1}$] |
| $r_{N,G} = 7.4439 \times 10^{9}$ | Maximum IFN-$\gamma$-mediated neutrophil recruitment [cells/day] | $\alpha_L = 1.3471 \times 10^{-3}$ | IL-6 production by macrophages and neutrophils [pg/ml $\text{cell}^{-1}$ $\text{day}^{-1}$] |
| $K_{N,G} = 1.9955 \times 10^{6}$ | IFN-$\gamma$ half-saturation (neutrophil recruitment) [pg/ml] | $d_L = 1.8129$ | IL-6 decay rate [$\text{day}^{-1}$] |
| $d_{NK} = 0.44902$ | NK cell turnover rate [$\text{day}^{-1}$] | $K_V = 3.0381 \times 10^{5}$ | Virus half-saturation (IL-6 production) [copies] |

**Table S2.** Parameters, parameter estimates, and parameter meanings for the 9-compartment immunological mechanistic model developed through iterative prompting.

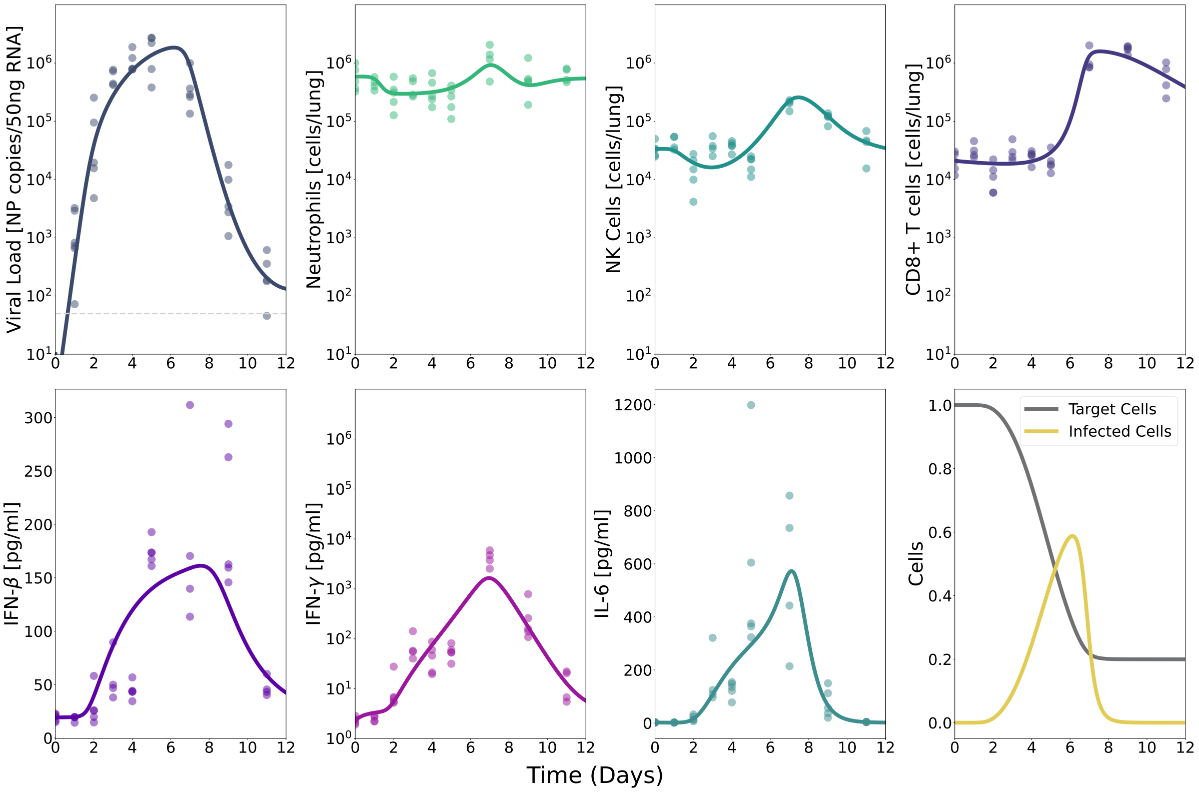



**Figure S2.** Fitted trajectories for 9-compartment system of ordinary differential equations modeling viral load, neutrophils, natural killer cells, CD8+ T cells, IFN-$\beta$, IFN-$\gamma$, IL-6, and fraction of target and infected cells (latent variables).

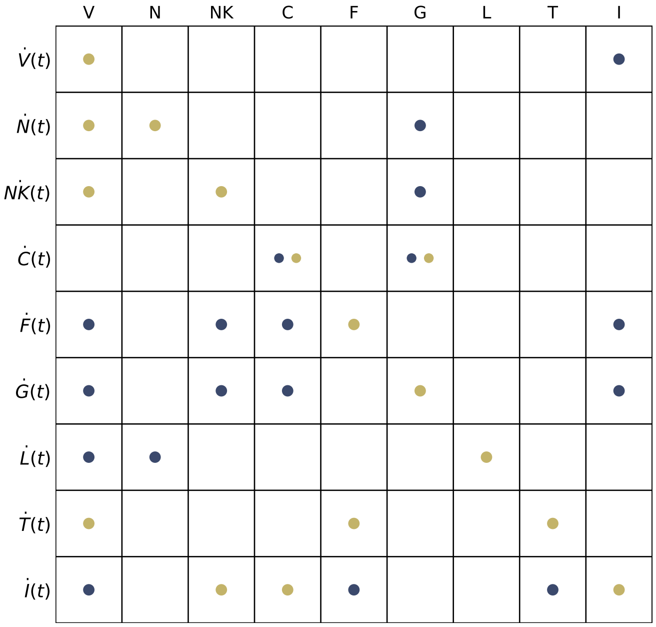



**Figure S3.** Connectivity matrix for 9-compartment ODE model. The x-axis represents the variables and the y-axis represents the system of equations. Blue dots denote variables that feed into the system and yellow dots denote variables that drain the system.

The above figure shows the connectivity of the system. During the prompting process, commands were kept more vague in order to gauge how Claude would interpret the prompts. For the development of this 9-compartment model, the specification that the system be fully connected was not stated, and despite this lack of instruction, all but one equation, $\dot{L}(t)$, was fully connected to the system.

#### S3 21-Variable Mechanistic Model: Iterative Prompting Results

Given the results from the 9-compartment mechanistic model, the next step taken in developing this plan was to instruct Claude Code to use all the variables to build a fully-connected mechanistic model that was biologically and immunologically relevant.

$$
\left\{
\begin{array}{l}
\dot{V}(t) = p_v I - cV, \\
\dot{M}(t) = d_M M_0 - d_M M - \dfrac{k_{M,V} MV}{K_{VM} + V} + \dfrac{r_{M,M_c} M_c}{K_{M_c} + M_c} + \dfrac{r_{M,G_m} G_m}{K_{G_m,M} + G_m}, \\
\dot{N}(t) = d_N N_0 - d_N N - \dfrac{r_N NV}{K_N + V} + \dfrac{r_{N,G} G}{K_{N,G} + G} + \dfrac{r_{N,I_{17}} I_{17}}{K_{I_{17},N} + I_{17}} + \dfrac{r_{N,IL1B} B}{K_{B,N} + B} + \dfrac{r_{N,G_m} G_m}{K_{G_m,N} + G_m}, \\
\dot{NK}(t) = d_{NK} NK_0 - d_{NK} NK - \dfrac{r_{NKV} NKV}{K_{V,NK} + V} + \dfrac{r_{NKG} G}{K_{G,NK} + G} + \dfrac{r_{NK,I_{12}} I_{12}}{K_{I_{12},NK} + I_{12}} + \dfrac{r_{NK,L6} L}{K_{L6,NK} + L} + \dfrac{r_{NK,F} F}{K_{F,NK} + F}, \\
\dot{T}_4(t) = d_{T_4} T_{40} - d_{T_4} T_4 - \dfrac{k_{T_4 V} T_4 V}{K_{VT_4} + V} + \dfrac{r_{T4} T_4 I_{12}}{K_{I_{12},T4} + I_{12}} \max\left(0, 1 - \dfrac{T_4}{T_{4,\max}}\right), \\
\dot{C}(t) = d_C C_0 - d_C C - \dfrac{d_{C,c} C K_{G,c}}{G + K_{G,c}} + \dfrac{r_C CG}{K_G + G} \max\left(0, 1 - \dfrac{C}{C_{\max}}\right), \\
\dot{F}(t) = d_F F_0 - d_F F + \alpha_{F,I} I + \dfrac{\alpha_{F,M} MV}{K_{V,F} + V} + \dfrac{\alpha_{F,V} V}{K_{V,F} + V} + \alpha_{F,NK} NK, \\
\dot{G}(t) = d_G G_0 - d_G G + \alpha_{G,C} C + \alpha_{G,NK} NKI + \alpha_{G,NK2} NK + \alpha_{G,T4} T_4 + \dfrac{\alpha_{G,V} V}{K_{G,V} + V} + \dfrac{\alpha_{G,I_{27}} I_{27}}{K_{I_{27},G} + I_{27}}, \\
\dot{A}(t) = d_A A_0 - d_A A + \dfrac{\alpha_{A,M} MI}{K_{I,A} + I} - \dfrac{k_{P,A} PA}{K_{P,A} + P}, \\
\dot{M_c}(t) = d_{M_c} M_{c0} - d_{M_c} Mc + \alpha_{M_c,I} I + \dfrac{\alpha_{M_c,M} MI}{K_{I,M_c} + I}, \\
\dot{G_m}(t) = d_{G_m} G_{m0} - d_{G_m} G_m + \alpha_{G_m,I} I + \dfrac{\alpha_{G_m,M} MV}{K_{V,G_m} + V}, \\
\dot{P}(t) = d_P P_0 - d_P P + \dfrac{\alpha_{P,M} MG}{K_{G,P} + G} + \alpha_{P,T_4} T_4, \\
\dot{I}_{1a}(t) = d_{I_{1a}} I_{1a0} - d_{I_{1a}} I_{1a} + \alpha_{I_{1a},I} I + \dfrac{\alpha_{I_{1a},M} MV}{K_{V,I_{1a}} + V}, \\
\dot{B}(t) = d_B B_0 - d_B B + \dfrac{\alpha_{B,M} MV}{K_{V,B} + V} + \alpha_{B,I} I, \\
\dot{L}(t) = d_L L_0 + \dfrac{\alpha_L (M + N) V}{K_{V,L} + V} + \dfrac{\alpha_{L,I_{1a}} M I_{1a}}{K_{I_{1a},L} + I_{1a}} - d_L L, \\
\dot{I}_{12}(t) = d_{I_{12}} I_{120} - d_{I_{12}} I_{12} + \dfrac{\alpha_{I_{12},M} MI}{K_{I,I_{12}} + I} - \dfrac{k_{P,I_{12}} P I_{12}}{K_{P,I_{12}} + P}, \\
\dot{I}_{17}(t) = d_{I_{17}} I_{170} - d_{I_{17}} I_{17} + \dfrac{\alpha_{I_{17},T_4} T_4 I_{23}}{K_{I_{23},I_{17}} + I_{23}} + \alpha_{I_{17},NK} NK - \dfrac{k_{I_{27},I_{17}} I_{27} I_{17}}{K_{I_{27},I_{17}} + I_{27}}, \\
\dot{I}_{23}(t) = d_{I_{23}} I_{230} - d_{I_{23}} I_{23} + \dfrac{\alpha_{I_{23},M} MV}{K_{V,I_{23}} + V}, \\
\dot{I}_{27}(t) = d_{I_{27}} I_{270} - d_{I_{27}} I_{27} + \dfrac{\alpha_{I_{27},M} MV}{K_{V,I_{27}} + V}, \\
\dot{T}(t) = -\beta TV \left(\dfrac{1}{1 + \varphi_F F}\right) \max\left(0, 1 - \dfrac{5I}{T + I}\right), \\
\dot{I}(t) = \beta TV \left(\dfrac{1}{1 + \varphi_F F}\right) \max\left(0, 1 - \dfrac{5I}{T + I}\right) - \delta I - k_C CI - k_{NK} NKI - k_M MI - \dfrac{k_A AI}{K_{A,\text{sat}} + A}
\end{array}
\right.
\tag{S4}
$$

where $V$ is viral load [NP copies/50ng RNA], $M$ is alveolar macrophages [pg/mL], $N$ is neutrophils [cells], $NK$ is natural killer cells [cells], $T_4$ is CD4+ T cells [cells], $C$ is CD8+ T cells [cells], $F$ is IFN-$\beta$ [pg/mL], $G$ is IFN-$\gamma$ [pg/mL], $A$ is TNF-$\alpha$ [pg/mL], $M_c$ is MCP-1 [pg/mL], $G_m$ is GM-CSF [pg/mL], $P$ is IL-10 [pg/mL], $I_{1\alpha}$ is IL-1$\alpha$ [pg/mL], $B$ is IL-1$\beta$ [pg/mL], $L$

is IL-6 [pg/mL], $I_{12}$ is IL-12p70 [pg/mL], $I_{17}$ is IL-17a, $I_{23}$ is IL-23 [pg/mL], $I_{27}$ is IL-27 [pg/mL], $T$ represents target cells (represented as a fraction), and $I$ is infected cells (fraction of cells).

| Parameter Estimate | Meaning | Parameter Estimate | Meaning |
| --- | --- | --- | --- |
| $\beta = 9.3688 \times 10^{-7}$ | Epithelial-cell infection rate [copies$^{-1}$ day$^{-1}$] | $K_{I,A} = 0.00049446$ | Infected-cell half-saturation for TNF-$\alpha$ production [fraction] |
| $\delta = 1.8301 \times 10^{-5}$ | Natural infected-cell death rate [day$^{-1}$] | $d_B = 0.7538$ | IL-1$\beta$ decay rate [day$^{-1}$] |
| $p = 1.8659 \times 10^{7}$ | Virion production per infected cell [copies/day] | $\alpha_{B,M} = 9.6933 \times 10^{-5}$ | Virus-induced macrophage IL-1$\beta$ production [pg/ml cell$^{-1}$ day$^{-1}$] |
| $c = 2.3042$ | Free-virus clearance rate [day$^{-1}$] | $K_{V,B} = 23952$ | Viral half-saturation for IL-1$\beta$ production [copies] |
| $\varphi_F = 0.0072996$ | IFN-$\beta$ protection against infection [(pg/ml)$^{-1}$] | $\alpha_{B,I} = 9.8321$ | Infected-cell-mediated IL-1$\beta$ release [pg/ml day$^{-1}$] |
| $k_C = 1.1899 \times 10^{-5}$ | CD8$^{+}$ CTL-mediated infected-cell killing [cell$^{-1}$ day$^{-1}$] | $d_{I1a} = 4.3607$ | IL-1$\alpha$ decay rate [day$^{-1}$] |
| $k_{\mathrm{NK}} = 4.2677 \times 10^{-10}$ | NK-cell-mediated infected-cell killing [cell$^{-1}$ day$^{-1}$] | $\alpha_{I1a,I} = 143.42$ | Infected-cell-mediated IL-1$\alpha$ release [pg/ml day$^{-1}$] |
| $k_M = 9.069 \times 10^{-7}$ | Macrophage-mediated infected-cell killing [cell$^{-1}$ day$^{-1}$] | $\alpha_{I1a,M} = 0.00010281$ | Virus-induced macrophage IL-1$\alpha$ production [pg/ml cell$^{-1}$ day$^{-1}$] |
| $\alpha_{F,I} = 0.0541$ | IFN-$\beta$ production by infected cells [pg/ml day$^{-1}$] | $K_{V,I1a} = 3572.5$ | Viral half-saturation for IL-1$\alpha$ production [copies] |
| $\alpha_{F,M} = 0.070831$ | Virus-stimulated macrophage IFN-$\beta$ production [pg/ml cell$^{-1}$ day$^{-1}$] | $d_P = 5.6654$ | IL-10 decay rate [day$^{-1}$] |
| $\alpha_{F,V} = 7.1596$ | Maximum virus-induced IFN-$\beta$ production [pg/ml day$^{-1}$] | $\alpha_{P,M} = 0.055775$ | IFN-$\gamma$-stimulated macrophage IL-10 production [pg/ml cell$^{-1}$ day$^{-1}$] |
| $K_{V,F} = 3637.1$ | Viral half-saturation for IFN-$\beta$ production [copies] | $K_{G,P} = 32736$ | IFN-$\gamma$ half-saturation for IL-10 production [pg/ml] |
| $\alpha_{F,\mathrm{NK}} = 0.00028919$ | IFN-$\beta$ production by NK cells [pg/ml cell$^{-1}$ day$^{-1}$] | $\alpha_{P,T4} = 3.2028 \times 10^{-5}$ | CD4$^{+}$ T-cell IL-10 production [pg/ml cell$^{-1}$ day$^{-1}$] |
| $d_F = 153.97$ | IFN-$\beta$ decay rate [day$^{-1}$] | $d_{Mc} = 0.68214$ | MCP-1/CCL2 decay rate [day$^{-1}$] |
| $d_N = 22.268$ | Neutrophil turnover rate [day$^{-1}$] | $\alpha_{Mc,I} = 923.65$ | Infected-cell-mediated MCP-1 production [pg/ml day$^{-1}$] |
| $r_N = 64.416$ | Virus-mediated neutrophil depletion rate [day$^{-1}$] | $\alpha_{Mc,M} = 0.00012964$ | Macrophage MCP-1 production stimulated by infected cells [pg/ml cell$^{-1}$ day$^{-1}$] |
| $K_N = 78327$ | Viral half-saturation for neutrophil depletion [copies] | $K_{I,Mc} = 0.0015874$ | Infected-cell half-saturation for MCP-1 production [fraction] |
| $r_{N,G} = 5.8526 \times 10^{9}$ | Maximum IFN-$\gamma$-driven neutrophil recruitment [cells/day] | $d_{I12} = 0.58445$ | IL-12p70 decay rate [day$^{-1}$] |
| $K_{N,G} = 2.3899 \times 10^{5}$ | IFN-$\gamma$ half-saturation for neutrophil recruitment [pg/ml] | $\alpha_{I12,M} = 0.0033471$ | Infected-cell-stimulated macrophage IL-12 production [pg/ml cell$^{-1}$ day$^{-1}$] |
| $r_{N,I17} = 3.6505 \times 10^{6}$ | Maximum IL-17A-mediated neutrophil recruitment [cells/day] | $K_{I,I12} = 1.3518$ | Infected-cell half-saturation for IL-12 production [fraction] |
| $K_{I17,N} = 51797$ | IL-17A half-saturation for neutrophil recruitment [pg/ml] | $d_{Gm} = 1.3145$ | GM-CSF decay rate [day$^{-1}$] |
| $d_{\mathrm{NK}} = 0.4011$ | NK-cell turnover rate [day$^{-1}$] | $\alpha_{Gm,I} = 148.24$ | Infected-cell GM-CSF production [pg/ml day$^{-1}$] |
| $r_{\mathrm{NKV}} = 0.97061$ | Virus-mediated NK-cell depletion rate [day$^{-1}$] | $\alpha_{Gm,M} = 7.1653 \times 10^{-5}$ | Virus-induced macrophage GM-CSF production [pg/ml cell$^{-1}$ day$^{-1}$] |
| $K_{V,\mathrm{NK}} = 1408.6$ | Viral half-saturation for NK-cell depletion [copies] | $K_{V,Gm} = 14499$ | Viral half-saturation for GM-CSF production [copies] |
| $r_{\mathrm{NKG}} = 1.1518 \times 10^{11}$ | Maximum IFN-$\gamma$-driven NK-cell expansion [cells/day] | $d_{I23} = 0.81119$ | IL-23 decay rate [day$^{-1}$] |
| $K_{G,\mathrm{NK}} = 4.4828 \times 10^{8}$ | IFN-$\gamma$ half-saturation for NK-cell expansion [pg/ml] | $\alpha_{I23,M} = 0.00040589$ | Virus-induced macrophage IL-23 production [pg/ml cell$^{-1}$ day$^{-1}$] |
| $r_{\mathrm{NK},I12} = 4.5849 \times 10^{6}$ | Maximum IL-12-driven NK-cell activation [cells/day] | $K_{V,I23} = 74866$ | Viral half-saturation for IL-23 production [copies] |
| $K_{I12,\mathrm{NK}} = 8422.3$ | IL-12 half-saturation for NK-cell activation [pg/ml] | $d_{I17} = 0.013218$ | IL-17A decay rate [day$^{-1}$] |
| $d_{T4} = 0.010578$ | CD4$^{+}$ T-cell turnover rate [day$^{-1}$] | $\alpha_{I17,T4} = 1.4792 \times 10^{-7}$ | IL-23-dependent CD4$^{+}$ Th17 IL-17A production [pg/ml cell$^{-1}$ day$^{-1}$] |
| $k_{T4,V} = 0.39731$ | Virus-mediated CD4$^{+}$ T-cell depletion rate [day$^{-1}$] | $K_{I23,I17} = 2.6268$ | IL-23 half-saturation for IL-17A production [pg/ml] |

Continued on next page

| Parameter Estimate | Meaning | Parameter Estimate | Meaning |
| --- | --- | --- | --- |
| $K_{V,T4} = 319.96$ | Viral half-saturation for $CD4^+$ depletion [copies] | $\alpha_{I17,\text{NK}} = 2.1438 \times 10^{-5}$ | NK-cell-mediated IL-17A production [pg/ml $\text{cell}^{-1}$ $\text{day}^{-1}$] |
| $r_{T4} = 21.05$ | IL-12-driven $CD4^+$ T-cell expansion rate [$\text{day}^{-1}$] | $d_{I27} = 0.23224$ | IL-27 decay rate [$\text{day}^{-1}$] |
| $K_{I12,T4} = 305.1$ | IL-12 half-saturation for $CD4^+$ expansion [pg/ml] | $\alpha_{I27,M} = 0.00026123$ | Virus-induced macrophage IL-27 production [pg/ml $\text{cell}^{-1}$ $\text{day}^{-1}$] |
| $T4_{\text{max}} = 6.3547 \times 10^5$ | $CD4^+$ T-cell carrying capacity [cells] | $K_{V,I27} = 17056$ | Viral half-saturation for IL-27 production [copies] |
| $d_C = 0.00014577$ | $CD8^+$ T-cell turnover rate [$\text{day}^{-1}$] | $k_A = 1.2336$ | Maximum TNF-$\alpha$-mediated infected-cell death rate [$\text{day}^{-1}$] |
| $d_{C,c} = 0.022887$ | $CD8^+$ T-cell contraction as IFN-$\gamma$ declines [$\text{day}^{-1}$] | $K_{A,\text{sat}} = 18.438$ | TNF-$\alpha$ half-saturation for infected-cell killing [pg/ml] |
| $K_{G,c} = 140.71$ | IFN-$\gamma$ half-saturation for $CD8^+$ contraction [pg/ml] | $r_{\text{NK},L6} = 158.47$ | Maximum IL-6-driven NK-cell expansion [cells/day] |
| $r_C = 1214.2$ | IFN-$\gamma$-dependent $CD8^+$ proliferation rate [$\text{day}^{-1}$] | $K_{L6,\text{NK}} = 145.87$ | IL-6 half-saturation for NK-cell activation [pg/ml] |
| $K_G = 6.3384 \times 10^5$ | IFN-$\gamma$ half-saturation for $CD8^+$ expansion [pg/ml] | $r_{\text{NK},F} = 673.9$ | Maximum IFN-$\beta$-driven NK-cell expansion [cells/day] |
| $C_{\text{max}} = 1.1062 \times 10^6$ | $CD8^+$ T-cell carrying capacity [cells] | $K_{F,\text{NK}} = 2.3604$ | IFN-$\beta$ half-saturation for NK-cell activation [pg/ml] |
| $\alpha_{G,C} = 4.134 \times 10^{-7}$ | IFN-$\gamma$ production by $CD8^+$ T cells [pg/ml $\text{cell}^{-1}$ $\text{day}^{-1}$] | $r_{N,\text{IL1B}} = 1110.9$ | Maximum IL-1$\beta$-mediated neutrophil recruitment [cells/day] |
| $\alpha_{G,\text{NK}} = 0.36007$ | Infected-cell-dependent NK IFN-$\gamma$ production [pg/ml $\text{cell}^{-1}$ $\text{day}^{-1}$] | $K_{B,N} = 137.89$ | IL-1$\beta$ half-saturation for neutrophil recruitment [pg/ml] |
| $\alpha_{G,\text{NK2}} = 8.9226 \times 10^{-8}$ | Direct NK-cell IFN-$\gamma$ production [pg/ml $\text{cell}^{-1}$ $\text{day}^{-1}$] | $r_{N,Gm} = 1339$ | Maximum GM-CSF-mediated neutrophil recruitment/survival [cells/day] |
| $\alpha_{G,T4} = 2.3075 \times 10^{-8}$ | IFN-$\gamma$ production by $CD4^+$ Th1 cells [pg/ml $\text{cell}^{-1}$ $\text{day}^{-1}$] | $K_{Gm,N} = 0.013185$ | GM-CSF half-saturation for neutrophil response [pg/ml] |
| $\alpha_{G,V} = 62.376$ | Maximum virus-induced IFN-$\gamma$ production [pg/ml $\text{day}^{-1}$] | $r_{M,Gm} = 731.62$ | Maximum GM-CSF-mediated macrophage replenishment [cells/day] |
| $K_{G,V} = 2342.2$ | Viral half-saturation for IFN-$\gamma$ production [copies] | $K_{Gm,M} = 0.68276$ | GM-CSF half-saturation for macrophage replenishment [pg/ml] |
| $d_G = 1.6377$ | IFN-$\gamma$ decay rate [$\text{day}^{-1}$] | $\alpha_{G,I27} = 0.058398$ | Maximum IL-27-mediated IFN-$\gamma$ production [pg/ml $\text{day}^{-1}$] |
| $\alpha_L = 0.58338$ | Virus-stimulated IL-6 production by macrophages and neutrophils [pg/ml $\text{cell}^{-1}$ $\text{day}^{-1}$] | $K_{I27,G} = 2.0152$ | IL-27 half-saturation for IFN-$\gamma$ production [pg/ml] |
| $d_L = 13.688$ | IL-6 decay rate [$\text{day}^{-1}$] | $\alpha_{L,I1a} = 1.3526 \times 10^{-6}$ | IL-1$\alpha$-mediated macrophage IL-6 amplification [pg/ml $\text{cell}^{-1}$ $\text{day}^{-1}$] |
| $K_{V,L} = 8.009 \times 10^6$ | Viral half-saturation for IL-6 production [copies] | $K_{I1a,L} = 1.0947$ | IL-1$\alpha$ half-saturation for IL-6 amplification [pg/ml] |
| $d_M = 8.3189$ | Alveolar macrophage turnover rate [$\text{day}^{-1}$] | $k_{P,A} = 0.052002$ | IL-10-mediated TNF-$\alpha$ suppression rate [$\text{day}^{-1}$] |
| $k_{M,V} = 18.994$ | Virus-mediated alveolar macrophage depletion rate [$\text{day}^{-1}$] | $K_{P,A} = 47439$ | IL-10 half-saturation for TNF-$\alpha$ suppression [pg/ml] |
| $K_{V,M} = 9398$ | Viral half-saturation for macrophage depletion [copies] | $k_{P,I12} = 0.38367$ | IL-10-mediated IL-12 suppression rate [$\text{day}^{-1}$] |
| $r_{M,Mc} = 1.3377 \times 10^7$ | MCP-1-mediated macrophage replenishment rate [cells/day] | $K_{P,I12} = 5274.7$ | IL-10 half-saturation for IL-12 suppression [pg/ml] |
| $K_{Mc} = 125.5$ | MCP-1 half-saturation for macrophage replenishment [pg/ml] | $k_{I27,I17} = 2.6255$ | IL-27-mediated IL-17A suppression rate [$\text{day}^{-1}$] |
| $d_A = 0.87654$ | TNF-$\alpha$ decay rate [$\text{day}^{-1}$] | $K_{I27,I17} = 1158.5$ | IL-27 half-saturation for IL-17A suppression [pg/ml] |
| $\alpha_{A,M} = 6.9238 \times 10^{-5}$ | Infected-cell-stimulated macrophage TNF-$\alpha$ production [pg/ml $\text{cell}^{-1}$ $\text{day}^{-1}$] | | |

**Table S3.** Parameters, parameter estimates, and parameter meanings for the 21-compartment immunological mechanistic model developed through iterative prompting.

Table S3 shows all parameters included in the 21-compartment influenza infection model developed through iterative prompting, including their estimates and biological meanings.

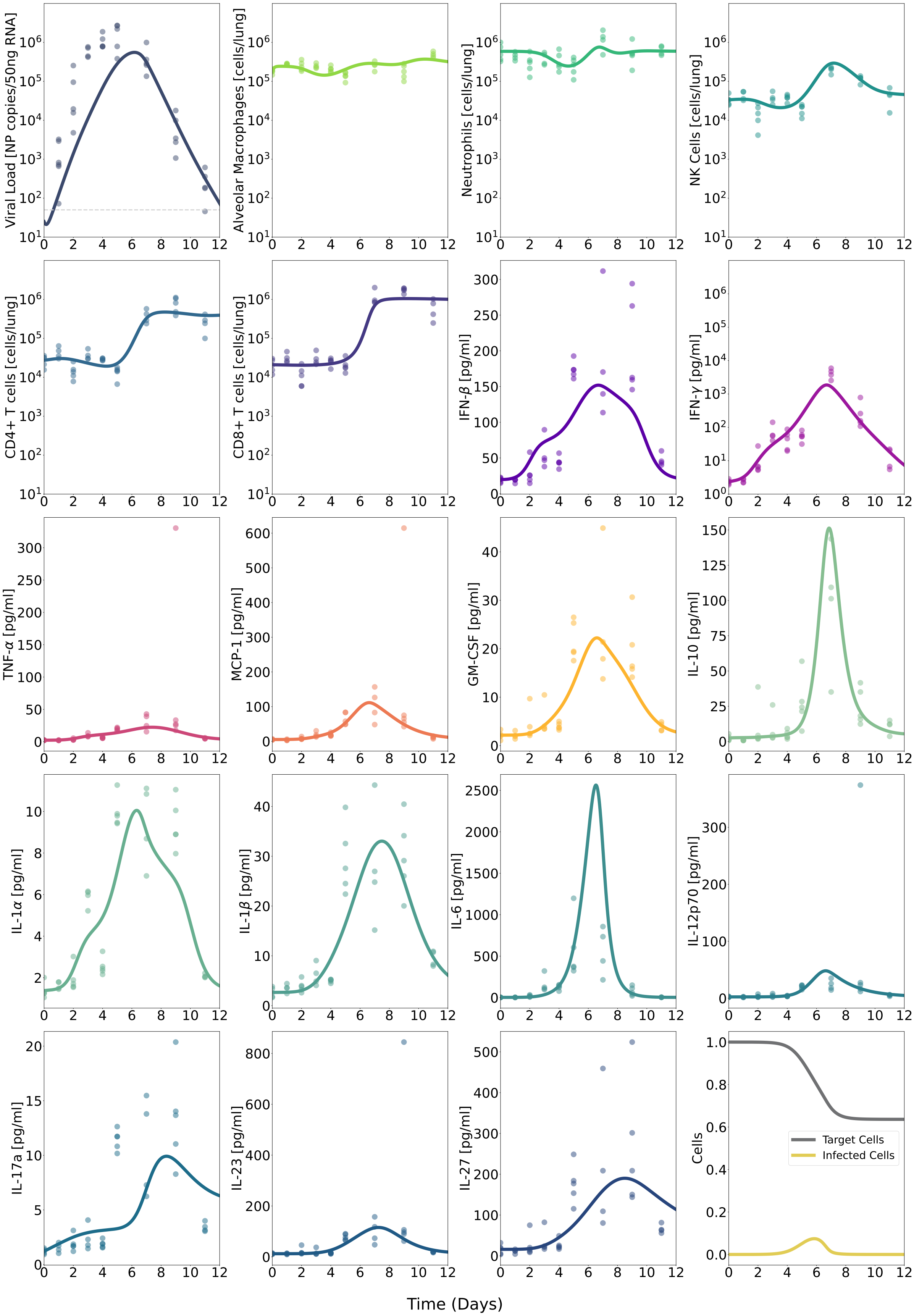


**Figure S4.** Fitted trajectories for 21-compartment system of ordinary differential equations modeling viral load, alveolar macrophages, neutrophils, natural killer cells, CD4+ T cells, CD8+ T cells, IFN-$\beta$, IFN-$\gamma$, TNF-$\alpha$, MCP-1, GM-CSF, IL-10, IL-1$\alpha$, IL-1$\beta$, IL-6, IL-12p70, IL-17a, IL-23, IL-27, and fraction of target and infected cells (latent variables).

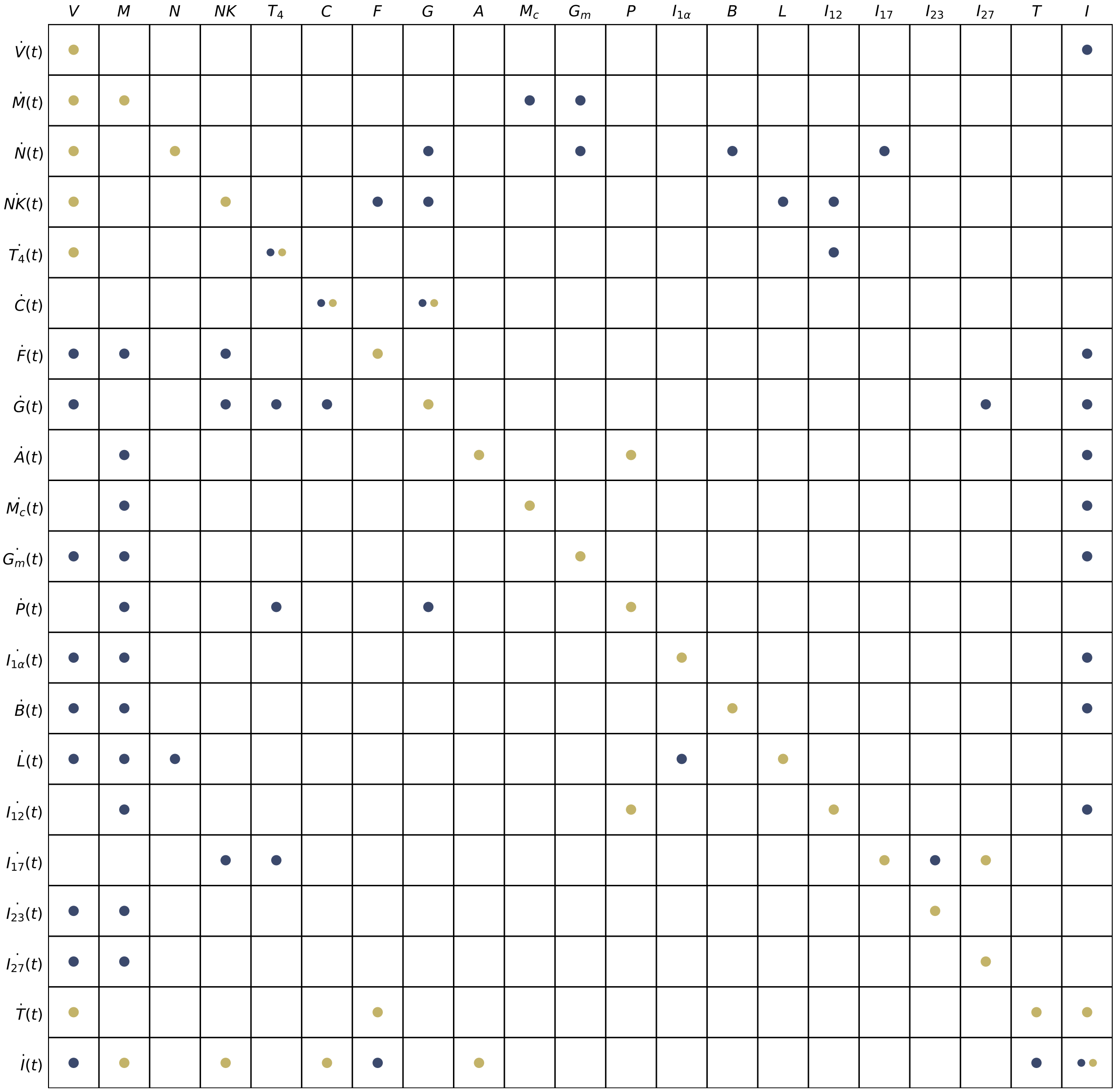


**Figure S5.** Connectivity matrix for 21-compartment ODE model (Model S4) developed through iterative prompting. The x-axis represents the variables and the y-axis represents the system of equations. Blue dots denote variables that feed into the system and yellow dots denote variables that drain the system.

### S4 Plan Results

#### S4.1 Lotka-Volterra Model: Plan Results

**A) Ground Truth Model**

$$\begin{cases} \dot{X}_1 = a_3X_1X_3 - a_2X_1X_2 - a_1X_1, \\ \dot{X}_2 = a_4X_1X_2 - a_6X_2X_3 - a_5X_2, \\ \dot{X}_3 = a_8X_2X_3 - a_7X_1X_3 - a_9X_3, \end{cases} \tag{3}$$

**B) Run 1 (WPS)**

$$\begin{cases} \dot{X}_1 = e_{13}a_{13}X_3X_1 - a_{21}X_1X_2 - m_1X_1, \\ \dot{X}_2 = e_{21}a_{21}X_1X_2 - a_{32}X_2X_3 - m_2X_2, \\ \dot{X}_3 = e_{32}a_{32}X_2X_3 - a_{13}X_3X_1 - m_3X_3, \end{cases} \tag{S5}$$

**C) Independent Run 2 (Ubuntu)**

$$\begin{cases} \dot{X}_1 = e_1a_{13}X_3X_1 - a_{21}X_1X_2 - m_1X_1, \\ \dot{X}_2 = e_2a_{21}X_1X_2 - a_{32}X_2X_3 - m_2X_2, \\ \dot{X}_3 = e_3a_{32}X_2X_3 - a_{13}X_3X_1 - m_3X_3, \end{cases} \tag{S6}$$

**D) Independent Run 3 (Linux Mint)**

$$\begin{cases} \dot{X}_1 = c_{13}X_1X_3 - a_{21}X_1X_2 - m_1X_1, \\ \dot{X}_2 = c_{21}X_2X_1 - a_{32}X_2X_3 - m_2X_2, \\ \dot{X}_3 = c_{32}X_3X_2 - a_{13}X_3X_1 - m_3X_3, \end{cases} \tag{S7}$$

**Figure S6.** System of ODEs for 3-predator Lotka-Volterra model. Panel A) presents the ground-truth model and panels B)-D) present the estimated model results from each of the three independent runs.

| Parameter | Estimate | Model | Parameter | Estimate | Model | Parameter | Estimate | Model |
|---|---|---|---|---|---|---|---|---|
| $a_3 = 0.15$ | $e_{13}a_{13} = 0.14837$ | S5 | $a_4 = 0.11$ | $e_{21}a_{21} = 0.10879$ | S5 | $a_8 = 0.12$ | $e_{32}a_{32} = 0.12243$ | S5 |
| | $e_1a_{13} = 0.14904$ | S6 | | $e_2a_{21} = 0.10872$ | S6 | | $e_3a_{32} = 0.12238$ | S6 |
| | $c_{13} = 0.14839$ | S7 | | $c_{21} = 0.10853$ | S7 | | $c_{32} = 0.12247$ | S7 |
| $a_2 = 0.16$ | $a_{21} = 0.16125$ | S5 | $a_6 = 0.12$ | $a_{32} = 0.11542$ | S5 | $a_7 = 0.04$ | $a_{13} = 0.04124$ | S5 |
| | $a_{21} = 0.16161$ | S6 | | $a_{32} = 0.11546$ | S6 | | $a_{13} = 0.04110$ | S6 |
| | $a_{21} = 0.16128$ | S7 | | $a_{32} = 0.11469$ | S7 | | $a_{13} = 0.04125$ | S7 |
| $a_1 = 0.18$ | $m_1 = 0.17296$ | S5 | $a_5 = 0.02$ | $m_2 = 0.02739$ | S5 | $a_9 = 0.02$ | $m_3 = 0.02052$ | S5 |
| | $m_1 = 0.17395$ | S6 | | $m_2 = 0.02751$ | S6 | | $m_3 = 0.02045$ | S6 |
| | $m_1 = 0.17302$ | S7 | | $m_2 = 0.02802$ | S7 | | $m_3 = 0.02058$ | S7 |

**Table S4.** Estimated parameters from each independent run compared to their corresponding ground-truth values for the 3-species Lotka-Volterra model. Subscripts under each estimated parameter symbol denote which independent run the estimate belongs to.

#### S4.2 Glycolysis Model: Plan Results

**A) Ground Truth Model**

$$
\begin{cases}
\dot{S}_{1_{GT}} = J_{0_{GT}} - v_{1_{GT}}, \\
\dot{S}_{2_{GT}} = 2v_{1_{GT}} - k_{2_{GT}} S_{2_{GT}} (N_{GT} - S_{5_{GT}}) - k_{6_{GT}} S_{2_{GT}} S_{5_{GT}}, \\
\dot{S}_{3_{GT}} = k_{2_{GT}} S_{2_{GT}} (N_{GT} - S_{5_{GT}}) - k_{3_{GT}} S_{3_{GT}} (A_{GT} - S_{6_{GT}}), \\
\dot{S}_{4_{GT}} = k_{3_{GT}} S_{3_{GT}} (A_{GT} - S_{6_{GT}}) - k_{4_{GT}} S_{4_{GT}} S_{5_{GT}} - \kappa_{GT} (S_{4_{GT}} - S_{7_{GT}}), \\
\dot{S}_{5_{GT}} = k_{2_{GT}} S_{2_{GT}} (N_{GT} - S_{5_{GT}}) - k_{4_{GT}} S_{4_{GT}} S_{5_{GT}} - k_{6_{GT}} S_{2_{GT}} S_{5_{GT}}, \\
\dot{S}_{6_{GT}} = -2v_{1_{GT}} + 2k_{3_{GT}} S_{3_{GT}} (A_{GT} - S_{6_{GT}}) - k_{5_{GT}} S_{6_{GT}}, \\
\dot{S}_{7_{GT}} = \psi_{GT} \kappa_{GT} (S_{4_{GT}} - S_{7_{GT}}) - k_{GT} S_{7_{GT}},
\end{cases}
\tag{4}
$$

**B) Independent Run 1 (WPS)**

$$
\begin{cases}
\dot{S}_{1_W} = J_{0_W} - v_{1_W}, \\
\dot{S}_{2_W} = 2v_{1_W} - k_{2_W} S_{2_W} (N_W - S_{5_W}) - k_{6_W} S_{2_W} S_{5_W}, \\
\dot{S}_{3_W} = k_{2_W} S_{2_W} (N_W - S_{5_W}) - k_{3_W} S_{3_W} (A_W - S_{6_W}), \\
\dot{S}_{4_W} = k_{3_W} S_{3_W} (A_W - S_{6_W}) - k_{4_W} S_{4_W} S_{5_W} - \kappa_W (S_{4_W} - S_{7_W}), \\
\dot{S}_{5_W} = k_{2_W} S_{2_W} (N_W - S_{5_W}) - k_{4_W} S_{4_W} S_{5_W} - k_{6_W} S_{2_W} S_{5_W}, \\
\dot{S}_{6_W} = -2v_{1_W} + 2k_{3_W} S_{3_W} (A_W - S_{6_W}) - k_{5_W} S_{6_W}, \\
\dot{S}_{7_W} = \psi_W \kappa_W (S_{4_W} - S_{7_W}) - k_W S_{7_W},
\end{cases}
\tag{S8}
$$

**C) Independent Run 2 (Ubuntu)**

$$
\begin{cases}
\dot{S}_{1_U} = J_{0_U} - v_{1_U}, \\
\dot{S}_{2_U} = 2v_{1_U} - k_{2_U} S_{2_U} (N_U - S_{5_U}) - k_{6_U} S_{2_U} S_{5_U}, \\
\dot{S}_{3_U} = k_{2_U} S_{2_U} (N_U - S_{5_U}) - k_{3_U} S_{3_U} (A_U - S_{6_U}), \\
\dot{S}_{4_U} = k_{3_U} S_{3_U} (A_U - S_{6_U}) - k_{4_U} S_{4_U} S_{5_U} - \kappa_U (S_{4_U} - S_{7_U}), \\
\dot{S}_{5_U} = k_{2_U} S_{2_U} (N_U - S_{5_U}) - k_{4_U} S_{4_U} S_{5_U} - k_{6_U} S_{2_U} S_{5_U}, \\
\dot{S}_{6_U} = -2v_{1_U} + 2k_{3_U} S_{3_U} (A_U - S_{6_U}) - k_{5_U} S_{6_U}, \\
\dot{S}_{7_U} = \psi_U \kappa_U (S_{4_U} - S_{7_U}) - k_U S_{7_U},
\end{cases}
\tag{S9}
$$

**D) Independent Run 3 (Linux Mint)**

$$
\begin{cases}
\dot{S}_{1_M} = J_{0_M} - v_{1_M}, \\
\dot{S}_{2_M} = 2v_{1_M} - k_{2_M} S_{2_M} (N_M - S_{5_M}) - k_{6_M} S_{2_M} S_{5_M}, \\
\dot{S}_{3_M} = k_{2_M} S_{2_M} (N_M - S_{5_M}) - k_{3_M} S_{3_M} (A_M - S_{6_M}), \\
\dot{S}_{4_M} = k_{3_M} S_{3_M} (A_M - S_{6_M}) - k_{4_M} S_{4_M} S_{5_M} - \kappa_M (S_{4_M} - S_{7_M}), \\
\dot{S}_{5_M} = k_{2_M} S_{2_M} (N_M - S_{5_M}) - k_{4_M} S_{4_M} S_{5_M} - k_{6_M} S_{2_M} S_{5_M}, \\
\dot{S}_{6_M} = -2v_{1_M} + 2k_{3_M} S_{3_M} (A_M - S_{6_M}) - k_{5_M} S_{6_M}, \\
\dot{S}_{7_M} = \psi_M \kappa_M (S_{4_M} - S_{7_M}) - k_M S_{7_M},
\end{cases}
\tag{S10}
$$

**Figure S7.** System of ODEs for 7-metabolite glycolysis model. Panel A) presents the ground-truth model and panels B)-D) present the estimated model results from each of the three independent runs. Subscripts on each variable and parameter denote the ground-truth (GT) or independent run (W for WPS, U for Ubuntu, and M for Linux Mint) each belongs to. For each system, $v_1 = \frac{k_1 S_1 S_6}{1 + \left(\frac{S_6}{K_1}\right)^q}$.

| Parameter | Estimate | Model | Parameter | Estimate | Model |
| --- | --- | --- | --- | --- | --- |
| $J_{0_{GT}} = 2.5$ | $J_{0_W} = 2.52035$ | S8 | $A_{GT} = 4.0$ | $A_W = 3.97886$ | S8 |
| | $J_{0_U} = 2.51189$ | S9 | | $A_U = 3.98000$ | S9 |
| | $J_{0_M} = 2.52103$ | S10 | | $A_M = 3.97587$ | S10 |
| $k_{1_{GT}} = 100.0$ | $k_{1_W} = 104.32871$ | S8 | $k_{4_{GT}} = 100.0$ | $k_{4_W} = 102.81846$ | S8 |
| | $k_{1_U} = 103.99202$ | S9 | | $k_{4_U} = 102.80163$ | S9 |
| | $k_{1_M} = 104.13414$ | S10 | | $k_{4_M} = 102.38708$ | S10 |
| $K_{1_{GT}} = 0.52$ | $K_{1_W} = 0.49921$ | S8 | $k_{5_{GT}} = 1.28$ | $k_{5_W} = 1.30316$ | S8 |
| | $K_{1_U} = 0.50004$ | S9 | | $k_{5_U} = 1.30317$ | S9 |
| | $K_{1_M} = 0.50112$ | S10 | | $k_{5_M} = 1.29817$ | S10 |
| $q_{GT} = 4$ | $q_W = 3.86325$ | S8 | $k_{6_{GT}} = 12.0$ | $k_{6_W} = 12.15804$ | S8 |
| | $q_U = 3.86600$ | S9 | | $k_{6_U} = 12.10598$ | S9 |
| | $q_M = 3.87281$ | S10 | | $k_{6_M} = 12.25709$ | S10 |
| $k_{2_{GT}} = 6.0$ | $k_{2_W} = 10.49778$ | S8 | $\kappa_{GT} = 13.0$ | $\kappa_W = 12.79589$ | S8 |
| | $k_{2_U} = 10.37528$ | S9 | | $\kappa_U = 12.73503$ | S9 |
| | $k_{2_M} = 10.06106$ | S10 | | $\kappa_M = 12.86519$ | S10 |
| $N_{GT} = 1.0$ | $N_W = 0.64116$ | S8 | $\psi_{GT} = 0.1$ | $\psi_W = 0.11044$ | S8 |
| | $N_U = 0.64700$ | S9 | | $\psi_U = 0.11100$ | S9 |
| | $N_M = 0.66060$ | S10 | | $\psi_M = 0.10934$ | S10 |
| $k_{3_{GT}} = 16.0$ | $k_{3_W} = 17.15429$ | S8 | $k_{GT} = 1.8$ | $k_W = 1.99810$ | S8 |
| | $k_{3_U} = 17.13957$ | S9 | | $k_U = 2.00909$ | S9 |
| | $k_{3_M} = 17.18974$ | S10 | | $k_M = 1.99668$ | S10 |

**Table S5.** Estimated parameters from each independent run compared to their corresponding ground-truth values for the 7-metabolite glycolysis model. Subscripts under each estimated parameter symbol denote which independent run the estimate belongs to ($W$ for WPS, $U$ for Ubuntu, and $M$ for Linux Mint).

#### S4.3 Influenza Infection Model: Plan Results

Upon the successful reconstruction of the Lotka-Volterra and glycolysis models, the next challenge we approached with our plan was the development of a fully-connected influenza infection model from the influenza mouse infection case study.

$$
\left\{
\begin{aligned}
\dot{V} &= p I - c V - k_{vAM} M V + \left[(c + k_{vAM} M_0) V_0 - p I_0\right]_+, \\
\dot{M} &= r_{AM} M \left(1 - \frac{M}{K_{AM}}\right) + a_{gm} G_m - m_{AM} M I - [\delta_M]_{\text{hom}} M - m_{V,am} M \frac{V}{K_V + V}, \\
\dot{N} &= [s_N]_{\text{hom}} + r_{17} I_{17} \frac{I}{K_{sense} + I} + r_{1a} I_{1\alpha} \frac{I}{K_{sense} + I} - d_N N - k_{NI} N I + r_{NN} N \frac{I}{K_{sense} + I} \frac{B}{K_{1b,N} + B} - m_{V,n} N \frac{V}{K_V + V} + r_{N,\gamma} \frac{I}{K_{sense} + I} \frac{G}{K_{N,\gamma} + G}, \\
\dot{NK} &= [s_{NK}]_{\text{hom}} - d_{NK} NK - k_{NKI} NK I + r_{NK,MCP} M_c \frac{I}{K_{sense} + I} + r_{NK,12} NK \frac{I}{K_{sense} + I} \frac{I_{12}}{K_{NK,12} + I_{12}} + r_{NK,\gamma} \frac{I}{K_{sense} + I} \frac{G}{K_{NK,\gamma} + G} - m_{V,nk} NK \frac{V}{K_V + V}, \\
\dot{T}_4 &= \left[s_{T_4}\right]_{\text{hom}} + \rho_4 T_4 \left(1 - \frac{T_4}{K_{T4}}\right) \frac{I}{K_{sense} + I} \frac{B}{K_{a4} + B} - d_{T4} T_4 + r_{4,\gamma} \frac{I}{K_{sense} + I} \frac{G}{K_{4,\gamma} + G} - m_{V,4} T_4 \frac{V}{K_V + V}, \\
\dot{C} &= [s_C]_{\text{hom}} + \rho_8 C \left(1 - \frac{C}{K_{T8}}\right) \frac{I}{K_{a8} + I} \left(1 + \frac{e_4 T_4}{K_{t4} + T_4}\right) - d_{T8} C - m_8 F C - m_{V,8} C \frac{V}{K_V + V}, \\
\dot{F} &= q_{\beta I} I + q_{\beta AM} M \frac{I}{K_{sense} + I} \left(1 + \frac{e_{act} G}{K_{act} + G}\right) + q_{\beta m} M_c - d_\beta F + [s_F]_{\text{hom}}, \\
\dot{G} &= \frac{q_{\gamma NK} NK I_{12}}{K_{g12} + I_{12}} + \frac{q_{\gamma T} (T_4 + C) I}{K_{gi} + I} + [s_G]_{\text{hom}} - d_\gamma G \left(1 + \frac{s_{10} P}{K_{s10} + P}\right), \\
\dot{A} &= q_T M \frac{I}{K_{sense} + I} \left(1 + \frac{e_{act} G}{K_{act} + G}\right) + q_{TT} (T_4 + C) \frac{I}{K_{sense} + I} - d_T A + [s_A]_{\text{hom}}, \\
\dot{M}_c &= q_{MI} I + q_{MAM} M \frac{I}{K_{sense} + I} \left(1 + \frac{e_{act} G}{K_{act} + G}\right) \left(1 + \frac{e_{tnf} A}{K_{tnf} + A}\right) - d_M M_c + [s_{M_c}]_{\text{hom}}, \\
\dot{G}_m &= q_{gmI} I + q_{gmT} T_4 \frac{I}{K_{sense} + I} + q_{gmAM} M \frac{I}{K_{sense} + I} \left(1 + \frac{e_{act} G}{K_{act} + G}\right) - d_{gm} G_m + [s_{G_m}]_{\text{hom}}, \\
\dot{P} &= q_{10T} T_4 \frac{I}{K_{sense} + I} \left(1 + \frac{e_{27i} I_{27}}{K_{27i} + I_{27}}\right) + q_{10AM} M \frac{I}{K_{sense} + I} \left(1 + \frac{e_{act} G}{K_{act} + G}\right) - d_{10} P + [s_P]_{\text{hom}}, \\
\dot{I}_{1\alpha} &= q_{1\alpha I} I + q_{1\alpha AM} M \frac{I}{K_{sense} + I} \left(1 + \frac{e_{act} G}{K_{act} + G}\right) - d_{1\alpha} I_{1\alpha} + \left[s_{I_{1\alpha}}\right]_{\text{hom}} + q_{1\alpha,d} \left(\delta_I I + k_{NK} NK I + k_{T8} C I\right), \\
\dot{B} &= q_{1\beta} M \frac{I}{K_{sense} + I} \left(1 + \frac{e_{act} G}{K_{act} + G}\right) + q_{1\beta N} N \frac{I}{K_{sense} + I} - d_{1\beta} B + [s_B]_{\text{hom}}, \\
\dot{L} &= q_{6I} I + q_{6AM} M \frac{I}{K_{sense} + I} \left(1 + \frac{e_{act} G}{K_{act} + G}\right) - d_6 L + [s_L]_{\text{hom}}, \\
\dot{I}_{12} &= q_{12} M \frac{I}{K_{sense} + I} \left(1 + \frac{e_{act} G}{K_{act} + G}\right) - d_{12} I_{12} + \left[s_{I_{12}}\right]_{\text{hom}}, \\
\dot{I}_{17} &= q_{17T} T_4 \frac{I}{K_{sense} + I} \frac{I_{23} + B + w_6 L}{K_{17} + I_{23} + B + w_6 L} + q_{17b} T_4 \frac{I}{K_{sense} + I} - d_{17} I_{17} + \left[s_{I_{17}}\right]_{\text{hom}}, \\
\dot{I}_{23} &= q_{23} M \frac{I}{K_{sense} + I} \left(1 + \frac{e_{act} G}{K_{act} + G}\right) - d_{23} I_{23} + \left[s_{I_{23}}\right]_{\text{hom}}, \\
\dot{I}_{27} &= q_{27} M \frac{I}{K_{sense} + I} \left(1 + \frac{e_{act} G}{K_{act} + G}\right) - d_{27} I_{27} + \left[s_{I_{27}}\right]_{\text{hom}}, \\
\dot{E}_P &= g_U E_P \left[1 - \frac{E_P}{K_U}\right]_+ \left(1 + \frac{e_{gm} G_m}{K_{gm} + G_m}\right) - (\delta_I + k_{NK} NK + k_{T8} C) F_I E_P, \\
\dot{F}_I &= \frac{1}{\max(E_P, 1)} \frac{\beta V U}{1 + F/K_f} \left[1 - \frac{F_I}{F_{I,max}}\right]_+ - \frac{F_I}{\max(E_P, 1)} \left\{ g_U E_P \left[1 - \frac{E_P}{K_U}\right]_+ \left(1 + \frac{e_{gm} G_m}{K_{gm} + G_m}\right) - (\delta_I + k_{NK} NK + k_{T8} C) F_I E_P \right\} - \delta_I F_I - k_{NK} NK F_I - k_{T8} C F_I,
\end{aligned}
\right.
\tag{S11}
$$

where $V$ is viral load [NP copies/50ng RNA], $M$ is alveolar macrophages [pg/mL], $N$ is neutrophils [cells], $NK$ is natural killer cells [cells], $T_4$ is CD4+ T cells [cells], $C$ is CD8+ T cells [cells], $F$ is IFN-$\beta$ [pg/mL], $G$ is IFN-$\gamma$ [pg/mL], $A$ is TNF-$\alpha$ [pg/mL], $M_c$ is MCP-1 [pg/mL], $G_m$ is GM-CSF [pg/mL], $P$ is IL-10 [pg/mL], $I_{1\alpha}$ is IL-1$\alpha$ [pg/mL], $B$ is IL-1$\beta$ [pg/mL], $L$ is IL-6 [pg/mL], $I_{12}$ is IL-12p70 [pg/mL], $I_{17}$ is IL-17a, $I_{23}$ is IL-23 [pg/mL], $I_{27}$ is IL-27 [pg/mL], $E_P$ represents total airway epithelium [cells], $F_I$ is infected fraction of airway epithelium (fraction of cells), and target and infected cells are represented by $T = (1 - F_I)E_P$ and $I = F_I E_P$, respectively. Additionally:

$$
[\delta_M]_{\text{hom}} = \left[ r_{AM} \left(1 - \frac{M_0}{K_{AM}}\right) + \frac{a_{gm} G_{m,0}}{M_0} - m_{AM} I_0 - m_{V,am} \frac{V_0}{K_V + V_0} \right]_+
$$

$$
\begin{aligned}
[s_N]_{\text{hom}} = \Bigg[ & d_N N_0 + k_{NI} N_0 I_0 + m_{V,n} N_0 \frac{V_0}{K_V + V_0} - r_{17} I_{17,0} \frac{I_0}{K_{sense} + I_0} - r_{1a} I_{1\alpha,0} \frac{I_0}{K_{sense} + I_0} \\
& - r_{NN} N_0 \frac{I_0}{K_{sense} + I_0} \frac{B_0}{K_{1b,N} + B_0} - r_{N,\gamma} \frac{I_0}{K_{sense} + I_0} \frac{G_0}{K_{N,\gamma} + G_0} \Bigg]_+
\end{aligned}
$$

$$
\begin{aligned}
[s_{NK}]_{\text{hom}} = \Bigg[ & d_{NK} NK_0 + k_{NKI} NK_0 I_0 + m_{V,nk} NK_0 \frac{V_0}{K_V + V_0} - r_{NK,MCP} M_{c,0} \frac{I_0}{K_{sense} + I_0} \\
& - r_{NK,12} NK_0 \frac{I_0}{K_{sense} + I_0} \frac{I_{12,0}}{K_{NK,12} + I_{12,0}} - r_{NK,\gamma} \frac{I_0}{K_{sense} + I_0} \frac{G_0}{K_{NK,\gamma} + G_0} \Bigg]_+
\end{aligned}
$$

$$
[s_{T_4}]_{\text{hom}} = \left[ d_{T4} T_{4,0} + m_{V,4} T_{4,0} \frac{V_0}{K_V + V_0} - \rho_4 T_{4,0} \left( 1 - \frac{T_{4,0}}{K_{T4}} \right) \frac{I_0}{K_{sense} + I_0} \frac{B_0}{K_{a4} + B_0} - r_{4,\gamma} \frac{I_0}{K_{sense} + I_0} \frac{G_0}{K_{4,\gamma} + G_0} \right]_+
$$

$$
[s_C]_{\text{hom}} = \left[ d_{T8} C_0 + m_8 F_0 C_0 + m_{V,8} C_0 \frac{V_0}{K_V + V_0} - \rho_8 C_0 \left( 1 - \frac{C_0}{K_{T8}} \right) \frac{I_0}{K_{a8} + I_0} \left( 1 + \frac{e_4 T_{4,0}}{K_{t4} + T_{4,0}} \right) \right]_+
$$

$$
[s_F]_{\text{hom}} = \left[ d_\beta F_0 - q_{\beta I} I_0 - q_{\beta AM} M_0 \frac{I_0}{K_{sense} + I_0} \left( 1 + \frac{e_{act} G_0}{K_{act} + G_0} \right) - q_{\beta m} M_{c,0} \right]_+
$$

$$
[s_G]_{\text{hom}} = \left[ d_\gamma G_0 \left( 1 + \frac{s_{10} P_0}{K_{s10} + P_0} \right) - \frac{q_{\gamma NK} NK_0 I_{12,0}}{K_{g12} + I_{12,0}} - \frac{q_{\gamma T} (T_{4,0} + C_0) I_0}{K_{gi} + I_0} \right]_+
$$

$$
[s_A]_{\text{hom}} = \left[ d_T A_0 - q_T M_0 \frac{I_0}{K_{sense} + I_0} \left( 1 + \frac{e_{act} G_0}{K_{act} + G_0} \right) - q_{TT} (T_{4,0} + C_0) \frac{I_0}{K_{sense} + I_0} \right]_+
$$

$$
[s_{M_c}]_{\text{hom}} = \left[ d_M M_{c,0} - q_{MI} I_0 - q_{MAM} M_0 \frac{I_0}{K_{sense} + I_0} \left( 1 + \frac{e_{act} G_0}{K_{act} + G_0} \right) \left( 1 + \frac{e_{tnf} A_0}{K_{tnf} + A_0} \right) \right]_+
$$

$$
[s_{G_m}]_{\text{hom}} = \left[ d_{gm} G_{m,0} - q_{gmI} I_0 - q_{gmT} T_{4,0} \frac{I_0}{K_{sense} + I_0} - q_{gmAM} M_0 \frac{I_0}{K_{sense} + I_0} \left( 1 + \frac{e_{act} G_0}{K_{act} + G_0} \right) \right]_+
$$

$$
[s_P]_{\text{hom}} = \left[ d_{10} P_0 - q_{10T} T_{4,0} \frac{I_0}{K_{sense} + I_0} \left( 1 + \frac{e_{27i} I_{27,0}}{K_{27i} + I_{27,0}} \right) - q_{10AM} M_0 \frac{I_0}{K_{sense} + I_0} \left( 1 + \frac{e_{act} G_0}{K_{act} + G_0} \right) \right]_+
$$

$$
\begin{aligned}
[s_{I_{1\alpha}}]_{\text{hom}} = \Bigg[ & d_{1\alpha} I_{1\alpha,0} - q_{1\alpha I} I_0 - q_{1\alpha AM} M_0 \frac{I_0}{K_{sense} + I_0} \left( 1 + \frac{e_{act} G_0}{K_{act} + G_0} \right) \\
& - q_{1\alpha,d} (\delta_I I_0 + k_{NK} NK_0 I_0 + k_{T8} C_0 I_0) \Bigg]_+
\end{aligned}
$$

$$
[s_B]_{\text{hom}} = \left[ d_{1\beta} B_0 - q_{1\beta} M_0 \frac{I_0}{K_{sense} + I_0} \left( 1 + \frac{e_{act} G_0}{K_{act} + G_0} \right) - q_{1\beta N} N_0 \frac{I_0}{K_{sense} + I_0} \right]_+
$$

$$
[s_L]_{\text{hom}} = \left[ d_6 L_0 - q_{6I} I_0 - q_{6AM} M_0 \frac{I_0}{K_{sense} + I_0} \left( 1 + \frac{e_{act} G_0}{K_{act} + G_0} \right) \right]_+
$$

$$
[s_{I_{12}}]_{\text{hom}} = \left[ d_{12} I_{12,0} - q_{12} M_0 \frac{I_0}{K_{sense} + I_0} \left( 1 + \frac{e_{act} G_0}{K_{act} + G_0} \right) \right]_+
$$

$$
[s_{I_{17}}]_{\text{hom}} = \left[ d_{17} I_{17,0} - q_{17T} T_{4,0} \frac{I_0}{K_{sense} + I_0} \frac{I_{23,0} + B_0 + w_6 L_0}{K_{17} + I_{23,0} + B_0 + w_6 L_0} - q_{17b} T_{4,0} \frac{I_0}{K_{sense} + I_0} \right]_+
$$

$$[s_{I_{23}}]_{\text{hom}} = \left[ d_{23} I_{23,0} - q_{23} M_0 \frac{I_0}{K_{sense} + I_0} \left( 1 + \frac{e_{act} G_0}{K_{act} + G_0} \right) \right]_+$$

$$[s_{I_{27}}]_{\text{hom}} = \left[ d_{27} I_{27,0} - q_{27} M_0 \frac{I_0}{K_{sense} + I_0} \left( 1 + \frac{e_{act} G_0}{K_{act} + G_0} \right) \right]_+$$

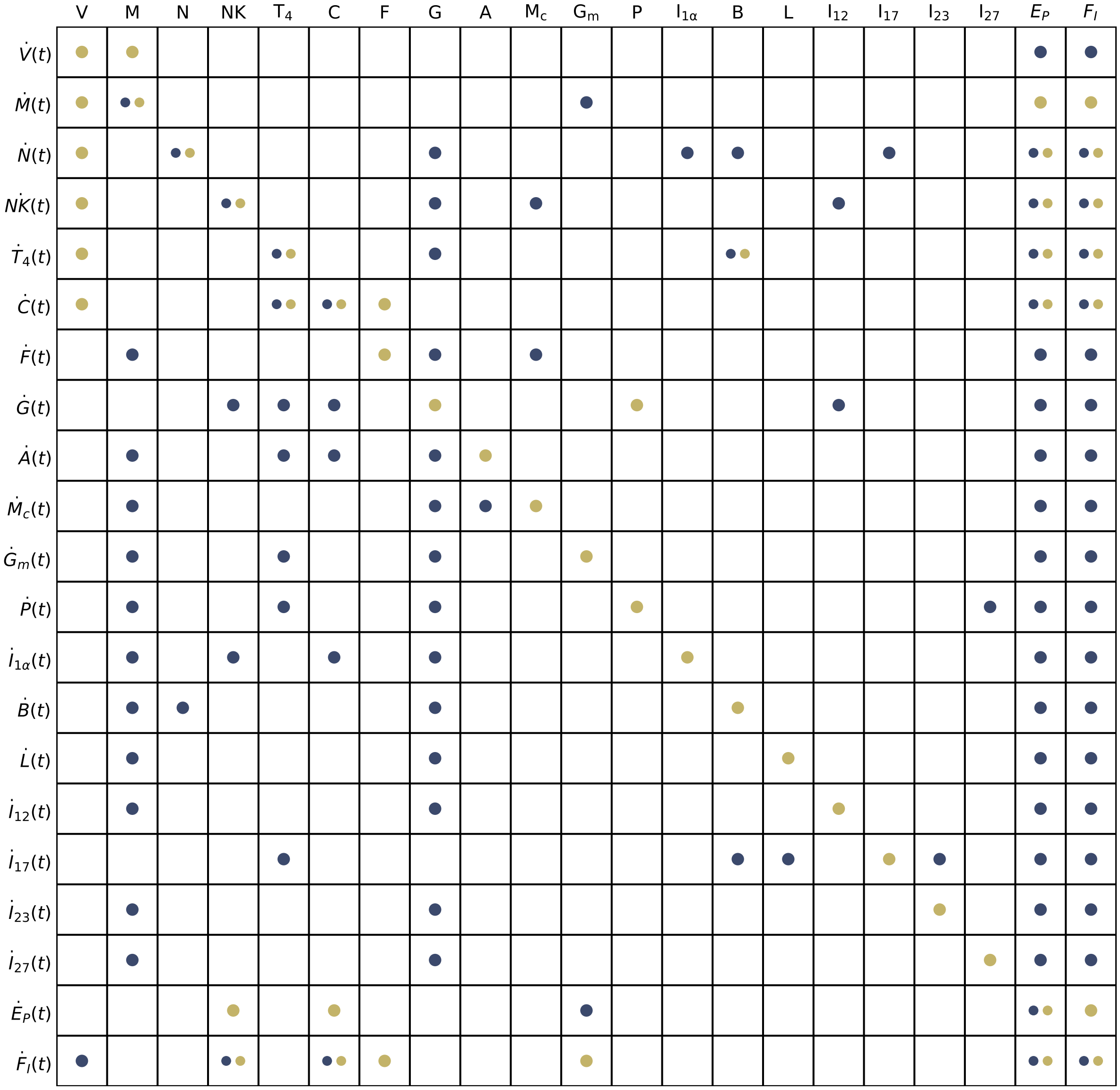



**Figure S8.** Connectivity matrix for 21-compartment ODE model (Model S11) developed through our structured plan. The x-axis represents the variables and the y-axis represents the system of equations. Blue dots denote variables that feed into the system and yellow dots denote variables that drain the system.

| Parameter Estimate | Meaning | Parameter Estimate | Meaning |
| --- | --- | --- | --- |
| $p = 10.69$ | Virion production rate per productively infected epithelial cell [(copies/50 ng RNA) $cell^{-1}$ $day^{-1}$] | $e_{tnf} = 11.93$ | Maximal fold-increase in macrophage MCP-1 output under saturating TNF-$\alpha$ [dimensionless] |
| $c = 1.306$ | First-order clearance rate of free virions from the airway [$day^{-1}$] | $K_{tnf} = 5.428$ | TNF-$\alpha$ concentration at which the MCP-1 amplification is half-maximal [pg/ml] |

Continued on next page

| Parameter Estimate | Meaning | Parameter Estimate | Meaning |
| --- | --- | --- | --- |
| $k_{vAM} = 5.935 \times 10^{-5}$ | Second-order rate of virion uptake by one alveolar macrophage [$cell^{-1}$ $day^{-1}$] | $d_M = 155.4$ | First-order clearance rate of MCP-1 from the airway [$day^{-1}$] |
| $g_U = 0.6064$ | Intrinsic per-capita renewal rate of airway epithelium [$day^{-1}$] | $q_{12} = 1.331 \times 10^{-5}$ | IL-12p70 secretion rate per resting alveolar macrophage [pg/ml $cell^{-1}$ $day^{-1}$] |
| $e_{gm} = 19.18$ | Maximal fold-increase in epithelial renewal under saturating GM-CSF [dimensionless] | $d_{12} = 2.314$ | First-order clearance rate of IL-12p70 from the airway [$day^{-1}$] |
| $K_{gm} = 4.494$ | GM-CSF concentration at which the repair-rate increase is half-maximal [pg/ml] | $q_{1\beta} = 2.663 \times 10^{-4}$ | IL-1$\beta$ secretion rate per resting alveolar macrophage [pg/ml $cell^{-1}$ $day^{-1}$] |
| $\beta = 7.951 \times 10^{-7}$ | Infectivity: rate of infection per virion per uninfected cell [(copies/50 ng RNA)$^{-1}$ $cell^{-1}$ $day^{-1}$] | $q_{1\beta N} = 3.196 \times 10^{-6}$ | IL-1$\beta$ secretion rate per lung neutrophil [pg/ml $cell^{-1}$ $day^{-1}$] |
| $F_{I,\text{max}} = 0.1462$ | Infected fraction of the epithelium at which new infection ceases [dimensionless] | $d_{1\beta} = 38.65$ | First-order clearance rate of IL-1$\beta$ from the airway [$day^{-1}$] |
| $K_f = 599.8$ | IFN-$\beta$ concentration at which effective infectivity is halved [pg/ml] | $q_{23} = 2.002 \times 10^{-4}$ | IL-23 secretion rate per resting alveolar macrophage [pg/ml $cell^{-1}$ $day^{-1}$] |
| $\delta_I = 1.415$ | Intrinsic (immune-independent) death rate of infected epithelial cells [$day^{-1}$] | $d_{23} = 9.305$ | First-order clearance rate of IL-23 from the airway [$day^{-1}$] |
| $k_{NK} = 1.789 \times 10^{-9}$ | Second-order rate at which one NK cell removes infected epithelial cells [$cell^{-1}$ $day^{-1}$] | $q_{27} = 1.044 \times 10^{-4}$ | IL-27 secretion rate per resting alveolar macrophage [pg/ml $cell^{-1}$ $day^{-1}$] |
| $k_{T8} = 1.785 \times 10^{-6}$ | Second-order rate at which one $CD8^+$ T cell removes infected cells [$cell^{-1}$ $day^{-1}$] | $d_{27} = 1.997$ | First-order clearance rate of IL-27 from the airway [$day^{-1}$] |
| $r_{AM} = 0.01081$ | Per-capita self-renewal rate of resident alveolar macrophages [$day^{-1}$] | $q_{17T} = 0.004501$ | Maximal IL-17a secretion rate per T cell under saturating induction [pg/ml $cell^{-1}$ $day^{-1}$] |
| $K_{AM} = 1.554 \times 10^{6}$ | Niche carrying capacity of the alveolar macrophage compartment [cells] | $K_{17} = 519.1$ | Summed inducer concentration at which IL-17a induction is half-maximal [pg/ml] |
| $a_{gm} = 5817$ | Alveolar macrophages generated per unit GM-CSF per day [cells/(pg/ml)/day] | $w_6 = 4.658$ | Potency of IL-6 relative to IL-23 and IL-1$\beta$ as an IL-17a inducer [dimensionless] |
| $m_{AM} = 2.035 \times 10^{-8}$ | Bimolecular rate at which encounters with infected cells kill an alveolar macrophage [$cell^{-1}$ $day^{-1}$] | $q_{17b} = 0.005686$ | Constitutive IL-17a secretion rate per resident T cell [pg/ml $cell^{-1}$ $day^{-1}$] |
| $r_{17} = 330.4$ | Neutrophils recruited per unit IL-17a per day [cells/(pg/ml)/day] | $d_{17} = 181.7$ | First-order clearance rate of IL-17a from the airway [$day^{-1}$] |
| $r_{1a} = 1959$ | Neutrophils recruited per unit IL-1$\alpha$ per day [cells/(pg/ml)/day] | $q_{\gamma NK} = 0.03256$ | IFN-$\gamma$ secretion rate per resting NK cell [pg/ml $cell^{-1}$ $day^{-1}$] |
| $d_N = 2.679$ | First-order turnover rate of lung neutrophils [$day^{-1}$] | $K_{g12} = 772.2$ | IL-12p70 concentration at which IFN-$\gamma$ amplification is half-maximal [pg/ml] |
| $k_{NI} = 2.745 \times 10^{-6}$ | Second-order rate of neutrophil consumption at infected epithelium [$cell^{-1}$ $day^{-1}$] | $q_{\gamma T} = 0.1455$ | IFN-$\gamma$ secretion rate per effector T cell [pg/ml $cell^{-1}$ $day^{-1}$] |
| $d_{NK} = 1.682$ | First-order turnover rate of lung NK cells [$day^{-1}$] | $K_{gi} = 1.585 \times 10^{5}$ | Infected-cell number at which T-cell IFN-$\gamma$ output is half-maximal [cells] |
| $k_{NKI} = 1.301 \times 10^{-6}$ | Second-order rate of NK loss at infected epithelium [$cell^{-1}$ $day^{-1}$] | $d_\gamma = 20.41$ | First-order clearance rate of IFN-$\gamma$ from the airway [$day^{-1}$] |
| $\rho_4 = 0.8718$ | Maximal per-capita proliferation rate of $CD4^+$ T cells under saturating antigen [$day^{-1}$] | $s_{10} = 7.641$ | Maximal fold-increase in IFN-$\gamma$ removal under saturating IL-10 [dimensionless] |
| $K_{T4} = 7.086 \times 10^{6}$ | Maximum attainable size of the lung $CD4^+$ T cell compartment (burst ceiling) [cells] | $K_{s10} = 2.074$ | IL-10 concentration at which the IFN-$\gamma$ suppression is half-maximal [pg/ml] |
| $K_{a4} = 181.7$ | IL-1$\beta$ concentration at which the CD4 expansion rate reaches half its maximum [pg/ml] | $q_{10T} = 3.917 \times 10^{-4}$ | IL-10 secretion rate per uninstructed T cell [pg/ml $cell^{-1}$ $day^{-1}$] |
| $d_{T4} = 0.05305$ | First-order turnover rate of lung $CD4^+$ T cells [$day^{-1}$] | $e_{27i} = 1.113$ | Maximal fold-increase in T cell IL-10 output under saturating IL-27 [dimensionless] |
| $\rho_8 = 1.439$ | Maximal per-capita proliferation rate of $CD8^+$ T cells under saturating antigen [$day^{-1}$] | $K_{27i} = 22.23$ | IL-27 concentration at which the IL-10 induction is half-maximal [pg/ml] |
| $K_{T8} = 4.857 \times 10^{6}$ | Maximum attainable size of the lung $CD8^+$ T cell compartment (burst ceiling) [cells] | $q_{10AM} = 2.858 \times 10^{-4}$ | IL-10 secretion rate per alveolar macrophage [pg/ml $cell^{-1}$ $day^{-1}$] |
| $K_{a8} = 2.002 \times 10^{6}$ | Infected-cell number at which CD8 proliferation is half-maximal [cells] | $d_{10} = 36.35$ | First-order clearance rate of IL-10 from the airway [$day^{-1}$] |
| $e_4 = 5.418$ | Maximal fold-increase in CD8 proliferation under saturating CD4 help [dimensionless] | $q_{gmI} = 1.448 \times 10^{-4}$ | GM-CSF secretion rate per infected epithelial cell [pg/ml $cell^{-1}$ $day^{-1}$] |
| $K_{t4} = 2.078 \times 10^{5}$ | $CD4^+$ T cell number at which the help effect is half-maximal [cells] | $q_{gmT} = 0.002931$ | GM-CSF secretion rate per effector $CD4^+$ T cell [pg/ml $cell^{-1}$ $day^{-1}$] |
| $d_{T8} = 0.05023$ | First-order turnover rate of lung $CD8^+$ T cells [$day^{-1}$] | $q_{gmAM} = 4.809 \times 10^{-5}$ | GM-CSF secretion rate per alveolar macrophage [pg/ml $cell^{-1}$ $day^{-1}$] |

Continued on next page

| Parameter Estimate | Meaning | Parameter Estimate | Meaning |
| --- | --- | --- | --- |
| $m_8 = 5.568 \times 10^{-5}$ | Rate of type I IFN-driven $CD8^+$ T cell attrition per unit IFN-$\beta$ [$(pg/ml)^{-1}$ $day^{-1}$] | $d_{gm} = 59.89$ | First-order clearance rate of GM-CSF from the airway [$day^{-1}$] |
| $K_{sense} = 2322$ | Infected-cell burden at which innate sensing reaches half of its maximal signalling [cells] | $r_{NK,MCP} = 948$ | NK cells recruited to the airway per unit MCP-1 per day [cells/(pg/ml)/day] |
| $e_{act} = 31.28$ | Maximal fold-increase in macrophage cytokine output under saturating IFN-$\gamma$ [dimensionless] | $q_{1\alpha,d} = 1.759 \times 10^{-5}$ | IL-1$\alpha$ released into the airway per infected cell killed [pg/ml $cell^{-1}$] |
| $K_{act} = 565$ | IFN-$\gamma$ concentration at which macrophage activation is half-maximal [pg/ml] | $r_{NK,12} = 0.06904$ | Maximal IL-12-driven per-capita NK expansion rate [$day^{-1}$] |
| $q_{\beta I} = 2.609 \times 10^{-7}$ | IFN-$\beta$ secretion rate per infected epithelial cell [pg/ml $cell^{-1}$ $day^{-1}$] | $K_{NK,12} = 18.87$ | IL-12p70 concentration at which NK expansion reaches half its maximum [pg/ml] |
| $q_{\beta AM} = 7.537 \times 10^{-4}$ | IFN-$\beta$ secretion rate per alveolar macrophage [pg/ml $cell^{-1}$ $day^{-1}$] | $r_{NN} = 0.01701$ | Maximal per-capita rate at which a lung neutrophil amplifies further neutrophil recruitment [$day^{-1}$] |
| $q_{\beta m} = 4.01$ | IFN-$\beta$ supplied per unit MCP-1 through the recruited $CCR2^+$ monocyte compartment [$day^{-1}$] | $K_{1b,N} = 4.759$ | IL-1$\beta$ concentration at which the amplification reaches half its maximum [pg/ml] |
| $d_{\beta} = 17$ | First-order clearance rate of IFN-$\beta$ from the airway [$day^{-1}$] | $r_{NK,\gamma} = 38730$ | Maximal IFN-$\gamma$-driven NK arrival rate into the lung [cells/day] |
| $q_{6I} = 0.007028$ | IL-6 secretion rate per infected epithelial cell [pg/ml $cell^{-1}$ $day^{-1}$] | $K_{NK,\gamma} = 453.1$ | IFN-$\gamma$ concentration at which NK arrival reaches half its maximum [pg/ml] |
| $q_{6AM} = 2.547 \times 10^{-4}$ | IL-6 secretion rate per alveolar macrophage [pg/ml $cell^{-1}$ $day^{-1}$] | $r_{4,\gamma} = 1.308 \times 10^{5}$ | Maximal IFN-$\gamma$-driven $CD4^+$ T cell arrival rate into the lung [cells/day] |
| $d_6 = 21.02$ | First-order clearance rate of IL-6 from the airway [$day^{-1}$] | $K_{4,\gamma} = 551.8$ | IFN-$\gamma$ concentration at which $CD4^+$ T cell arrival reaches half its maximum [pg/ml] |
| $q_{1\alpha I} = 2.331 \times 10^{-4}$ | IL-1$\alpha$ release rate per infected epithelial cell [pg/ml $cell^{-1}$ $day^{-1}$] | $m_{V,am} = 1.989$ | Maximal per-capita rate of virus-associated loss of alveolar macrophages [$day^{-1}$] |
| $q_{1\alpha AM} = 1.939 \times 10^{-4}$ | IL-1$\alpha$ release rate per alveolar macrophage [pg/ml $cell^{-1}$ $day^{-1}$] | $K_V = 1.059 \times 10^{7}$ | Viral load at which the virus-associated leukocyte loss reaches half its maximum [copies/50 ng RNA] |
| $d_{1\alpha} = 114.1$ | First-order clearance rate of IL-1$\alpha$ from the airway [$day^{-1}$] | $m_{V,n} = 0.2583$ | Maximal per-capita rate of virus-associated loss of lung neutrophils [$day^{-1}$] |
| $q_T = 0.001207$ | TNF-$\alpha$ secretion rate per resting alveolar macrophage [pg/ml $cell^{-1}$ $day^{-1}$] | $m_{V,nk} = 0.03004$ | Maximal per-capita rate of virus-associated loss of lung NK cells [$day^{-1}$] |
| $q_{TT} = 5.078 \times 10^{-4}$ | TNF-$\alpha$ secretion rate per effector T cell [pg/ml $cell^{-1}$ $day^{-1}$] | $m_{V,4} = 0.4019$ | Maximal per-capita rate of virus-associated loss of lung $CD4^+$ T cells [$day^{-1}$] |
| $d_T = 164$ | First-order clearance rate of TNF-$\alpha$ from the airway [$day^{-1}$] | $m_{V,8} = 0.03412$ | Maximal per-capita rate of virus-associated loss of lung $CD8^+$ T cells [$day^{-1}$] |
| $q_{MI} = 8.325 \times 10^{-8}$ | MCP-1 secretion rate per infected epithelial cell [pg/ml $cell^{-1}$ $day^{-1}$] | $r_{N,\gamma} = 1.12 \times 10^{7}$ | Maximal IFN-$\gamma$-driven neutrophil arrival rate into the lung [cells/day] |
| $q_{MAM} = 3.4 \times 10^{-4}$ | MCP-1 secretion rate per unstimulated alveolar macrophage [pg/ml $cell^{-1}$ $day^{-1}$] | $K_{N,\gamma} = 5378$ | IFN-$\gamma$ concentration at which neutrophil arrival reaches half its maximum [pg/ml] |

**Table S6.** Parameters, parameter estimates, and parameter meanings for the 21-compartment immunological mechanistic model developed using our mechanistic model development plan.

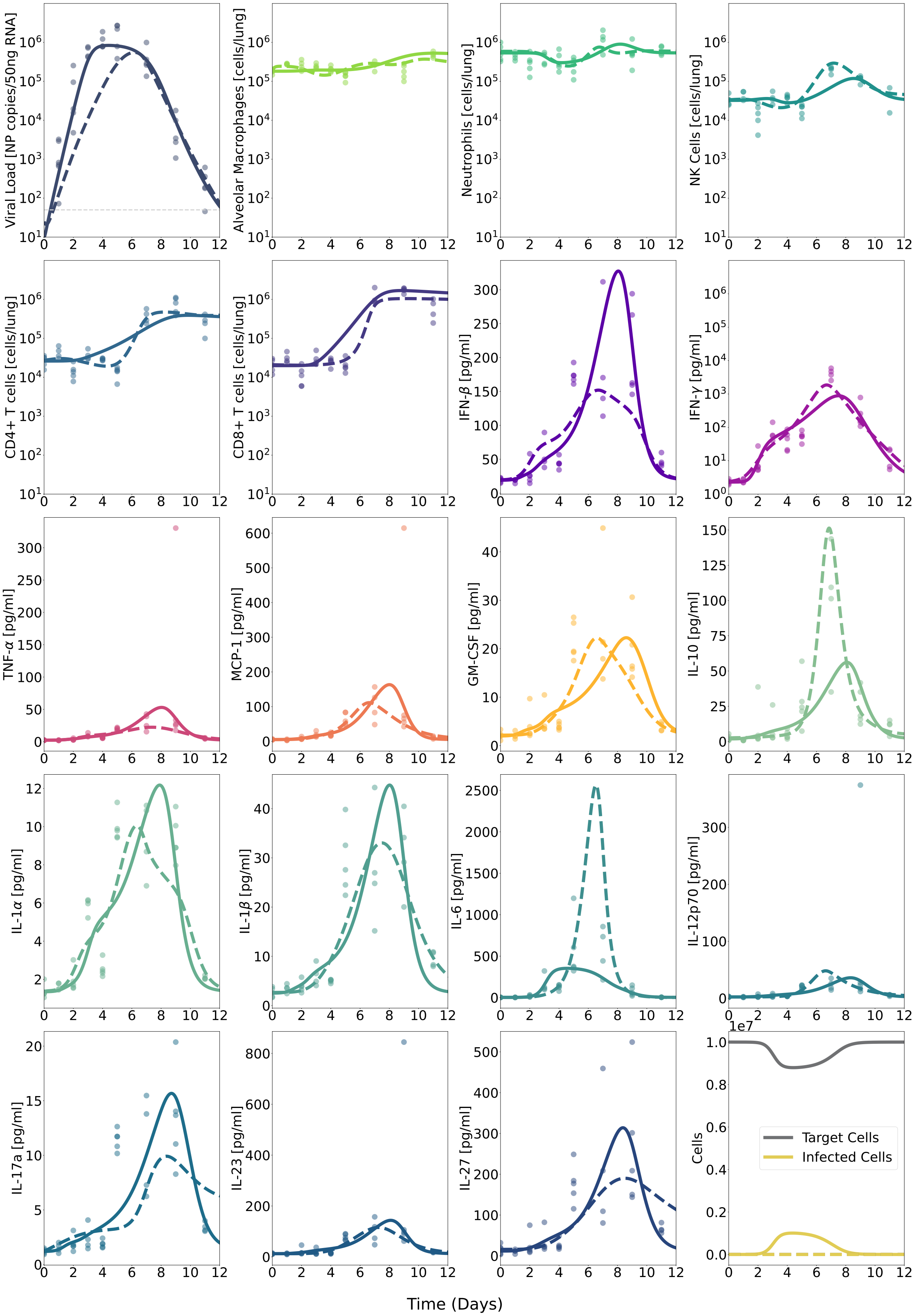


**Figure S9.** Fitted trajectories for 21-variable immunological mechanistic model developed from iterative prompting within the same context window (dashed lines) compared to model developed using the plan (solid lines).

### S5 Implementing the Plan

For each ground-truth model, we implemented the same prompts and plan instructions across all independent runs.

#### S5.1 Lotka-Volterra Plan Implementation

The following algorithm box shows what domain-relevant context was included, how many cores were used to run the simulation, and the prompt submitted to Claude Code for the Lotka-Volterra model.

**Plan Implementation for Lotka-Volterra System**

**Step 1:** @Mechanistic_Model_Development_Plan.md

**User-Specified Fields**

| Field | Required? | Your Value |
| --- | --- | --- |
| Domain / mechanism being modeled | **Required** | 3-species predatory-prey system |
| Known / assumed mechanisms or domain knowledge | Optional | |
| **Units for the time / state variables** | Optional | |
| Note on data layout | Optional | |
| **Unobserved (latent) variables to include** | Optional | |
| **Parameter search scale** | Optional | |
| **Error scale (RMSLE)** | Optional | |
| **CPU cores to use for fitting** | Optional | 10 |

**Step 2:** Initial prompt.

**Initial Prompt**

Implement @Mechanistic_Model_Development_Plan.md on @PredPrey_data.csv. Known: Predator-Prey dynamics between three species. All three species are predators. Kinetics MUST be reproduced.

#### S5.2 Glycolysis Plan Implementation

The following algorithm box shows what domain-relevant context was included, how many cores were used to run the simulation, and the prompt submitted to Claude Code for the glycolysis model.

##### Plan Implementation for Glycolysis System

**Step 1:** @Mechanistic_Model_Development_Plan.md

**User-Specified Fields**

| Field | Required? | Your Value |
| --- | --- | --- |
| Domain / mechanism being modeled | **Required** | 7-metabolite glycolysis reaction |
| Known / assumed mechanisms or domain knowledge | Optional | |
| **Units for the time / state variables** | Optional | |
| Note on data layout | Optional | |
| **Unobserved (latent) variables to include** | Optional | |
| **Parameter search scale** | Optional | |
| **Error scale (RMSLE)** | Optional | |
| **CPU cores to use for fitting** | Optional | 14 |

**Step 2:** Initial prompt.

**Initial Prompt**

Implement @Mechanistic_Model_Development_Plan.md on @S1data.csv, @S2data.csv, @S3data.csv, @S4data.csv, @S5data.csv, @S6data.csv, and @S7data.csv. Known: Glycolysis reaction of seven metabolites. Kinetics MUST be reproduced.

##### S5.3 Influenza Infection Plan Implementation

The following algorithm box shows what domain-relevant context was included, how many cores were used to run the simulation, and the prompt submitted to Claude Code for the influenza infection model.

**Plan Implementation for Influenza Infection Model**

**Step 1:** @Mechanistic_Model_Development_Plan.md

**User-Specified Fields**

| Field | Required? | Your Value |
| --- | --- | --- |
| Domain / mechanism being modeled | **Required** | Influenza infection within a mouse host |
| Known / assumed mechanisms or domain knowledge | Optional | |
| **Units for the time / state variables** | Optional | |
| Note on data layout | Optional | |
| **Unobserved (latent) variables to include** | Optional | Uninfected cells (U), infected cells (I) |
| **Parameter search scale** | Optional | |
| **Error scale (RMSLE)** | Optional | |
| **CPU cores to use for fitting** | Optional | 24 |

**Step 2:** Initial prompt.

**Initial Prompt**

Implement @Mechanistic_Model_Development_Plan.md on @cytokine_storm_data_UPDATE.csv. Known: Influenza infection in mouse host. The measured immune response to viral infection includes measurements for IL-23, IL-1$\alpha$, IFN-$\gamma$, TNF-$\alpha$, MCP-1, IL-12p70, IL-1$\beta$, IL-10, IL-6, IL-27, IL-17a, IFN-$\beta$, GM-CSF, alveolar macrophages (AMs), neutrophils, natural killer cells (NK cells), CD4+ T cells, and CD8+ T cells. For infected and uninfected cells (latent variables), infected cells should never exceed 20% of uninfected cells. Kinetics MUST be reproduced.
